# FSTL5 couples Activin signaling to a photoreceptor developmental program in Group 3 medulloblastoma

**DOI:** 10.64898/2026.12.16.770504

**Authors:** Valentina Lo Re, Corentin Claude, Véronique Marsaud, Hua Yu, Julie Talbot, Théo Lassale, Laurine Figeac, Irene Basili, Gabriele Cancila, Dorian Champelovier, Axel Benchetrit, Charlène Lasgi, Judith Souphron, Pascale Varlet, Kevin Beccaria, Christelle Dufour, Pierre Affaticati, Jacob Torrejon, Olivier Ayrault, Benjamin Bonneau

## Abstract

Group 3 medulloblastomas (G3 MB) frequently harbor aberrant expression of photoreceptor developmental program driven by the retina-specific transcription factors NRL and CRX, which also promote tumor progression. However, the mechanisms sustaining this cell-state commitment remain poorly understood. Here, surfaceome-focused proteomic analysis of a large cohort of medulloblastomas identified the secreted protein FSTL5 as a functional dependency of G3 MB. High FSTL5 expression in G3 MB is associated with metastatic disease at diagnosis, increased relapse, and poorer survival. FSTL5 promotes tumor cell proliferation and survival in vitro and tumor growth in vivo. Mechanistically, FSTL5 potentiates Activin signaling, leading to SMAD2/3-dependent activation of NRL and CRX. This tumor-associated mechanism parallels a physiological function of FSTL5 during retinal development. FSTL5 is expressed in the developing human and zebrafish retina, and fstl5 loss in zebrafish alters photoreceptor-associated gene expression, including NRL and CRX, and retinal organization. Together, these findings define an FSTL5-Activin-SMAD2/3-NRL/CRX axis that links retinal development to G3 MB tumorigenesis and reveal FSTL5 as a previously unrecognized regulator of a photoreceptor-associated developmental program co-opted by G3 MB.

## Introduction

Medulloblastoma (MB), the most common malignant pediatric brain tumor, remains a leading cause of childhood cancer mortality^1^. Multi-omics analysis has defined four major molecular subgroups: Wingless/Int (WNT), Sonic Hedgehog (SHH), Group 3 (G3), and Group 4 (G4), each characterized by distinct developmental origins, transcriptional and epigenetic programs, and clinical outcomes. Among these, G3 MBs, representing ∼25% of cases, are the most aggressive, marked by highly metastatic potential, a tendency to relapse, and poor survival. Although *MYC*-amplification (∼17% of G3) is a hallmark feature contributing to their aggressiveness, *MYC* overexpression alone is not sufficient to induce G3 MB tumorigenesis and requires additional cooperating events^2^. Consequently, additional amplifications, mutations, and chromosomal rearrangements render G3 MB highly heterogeneous, translating into variable biology and outcomes. In addition, several studies suggest that G3 and G4 MBs may in fact originate from the same unipolar brush cell (UBC) lineage with transformation occurring at different stage of differentiation^3,4^. These two subgroups could then be considered as a continuum^5^.

To account for the pronounced heterogeneity within G3-G4 MBs, methylome-based analysis identified eight subtypes (I to VIII) spanning G3 and G4^6^ while integrative DNA-methylation and gene expression profiling subdivided G3 and G4 into α, β, and γ subtypes^7^. These subclassifications shared common features and identified specific biological properties in G3 MBs. Subtype γ, which correspond mainly to subtype II^5^, is characterized by high *MYC* and ribosomal genes expression. Subtype β is composed of tumors from subtype I and II^5^ expressing a neuronal-like transcriptional program. In contrast, subtype α, encompassing subtype III and IV^5^, displays aberrant expression of retina-specific transcription factors, never observed in the normal cerebellum^7–9^. Within this subset, two retinal transcriptional factors (TFs), *NRL* and *CRX*, master regulators of rod and cone photoreceptors development, are highly expressed^9,10^ and have been implicated as drivers of G3 MB by promoting cell cycle progression and sustaining expression of the anti-apoptotic factor *BCL-XL*^11^. However, the upstream signals that may be at the origin of these heterogeneous cell states in G3 in MB remain poorly understood. Extracellular and cell-surface proteins are involved in cell-cell and cell-microenvironment communication that notably drive lineage-specific transcriptional states. We therefore reasoned that analysis of the MB surface-associated proteome could reveal drivers of G3-G4 heterogeneity. By analyzing a large international cohort of 384 fresh-frozen primary MB samples using an integrated multi-omics approach^12^, we investigated cell-surface proteins across MB subgroups and subtypes. Among these proteins, Follistatin-like protein 5 (FSTL5) emerged as the most highly and specifically expressed cell-surface protein in G3 MB, corroborating an earlier study linking FSTL5 expression in non-WNT/non-SHH MBs to poor prognosis, although its molecular function in MB has remained undetermined^13^. FSTL5 is a secreted glycoprotein belonging to the follistatin-like protein family, whose members regulate key developmental processes such as proliferation, migration, and organogenesis, mainly by modulating TGF-β superfamily signaling^14^. Beyond MB, FSTL5 has been reported in hepatocellular carcinoma (HCC), where it appears to act as a tumor suppressor by inhibiting the epithelial-mesenchymal transition^15^. Physiologically, FSTL5 is expressed in the cerebellum and the retina and is highly conserved across vertebrates^16^, suggesting an evolutionarily preserved role.

Here, we showed that elevated FSTL5 levels were significantly associated with aggressive clinical features in G3-G4 MB patients, including metastatic disease at diagnosis. Notably, despite no overall correlation between FSTL5 and MYC, their co-expression defined a higher-risk subset marked by increased relapse rates. Functionally, we demonstrated that genetic depletion of FSTL5, *in vitro* and *in vivo*, leads to decreased cell survival and tumor growth, accompanied by reduced cell viability and cell cycle arrest, indicating that FSTL5 is required for tumor progression. Interestingly, we discovered that knockdown of FSTL5 in G3 MB impacts the photoreceptor-associated transcriptional program, notably *NRL* and *CRX* expression. Moreover, using human fetal retinal samples transcriptomic data, we observed high *FSTL5* levels at early developmental stages, preceding *NRL* and *CRX* expressions. Its expression persists in differentiated rod and cone photoreceptors in both human and zebrafish, suggesting a conserved role for FSTL5 in normal retinal development. Supporting this, *fstl5* knockout in zebrafish embryos altered photoreceptor development at 5 days post-fertilization. Mechanistically, we showed that in G3 MB cell lines, Activin A treatment enhances NRL and CRX expression and promotes cell viability and growth. In contrast, *FSTL5* depletion led to a decrease in phosphorylation levels of SMAD2, a downstream effector of Activin signaling, and reduced Activin-induced upregulation of NRL and CRX, suggesting that FSTL5 acts as an upstream regulator that modulates Activin signaling pathway activity.

Overall, our data implicate FSTL5 as a driver of G3 MB tumorigenesis, linking it to the regulation of photoreceptor transcription factors via Activin signaling and show that this tumor-associated mechanism mirrors a physiological role for FSTL5 during retinal development.

## Results

### Characterization of surface-protein profiles in MB subgroups

Over the past decade, substantial efforts have been made to characterize medulloblastoma biology at the genomic, epigenetic, and transcriptomic levels, yet the signals driving G3 and G4 MB heterogeneity remains poorly defined. Because transcript abundance does not always reflect protein levels^17^, we reasoned that proteomic profiling could provide complementary insights into subgroup-specific biology^18,19^. To explore this path, we took advantage of a large multiomic cohort (COMICS) of 384 fresh-frozen primary MB for which proteome has been characterized^12^.

Using this substantial cohort, we focused on proteins expressed at the cell surface, as they play a pivotal role in cell-cell and cell-environment communication. Proteins annotated with “cell surface” and “secreted” cellular component terms in UniProt database, those annotated with “plasma membrane” and “extracellular region” cellular component GO terms, and proteins annotated as surface-proteins in the cell surface protein atlas^20^ were used as references for cell-surface or extracellular proteins. Among the 9,939 proteins identified by mass spectrometry, 3,943 were annotated as cell-surface or extracellular proteins, and the 2,543 detected in at least 66% of tumors were used for exploratory analysis. UMAP visualization performed on these surface-proteins at the proteomic level showed that the surfaceome profile is sufficient to discriminate subgroups, although some G3 and G4 cases showed overlap, reflecting their known biological proximity (Figure 1A, Supplementary Figure 1A). Surface-proteins expression profiles also stratify tumors according to the nine proteomic subtypes, as recently defined by Bernardi *et al*^12^ (Supplementary Figure 1B). In addition, an unsupervised consensus clustering approach^21,22^ enabled robust classification of tumors according to their molecular subgroups and proteome subtypes (Supplementary Figure 1C). In line with this, hierarchical clustering using the top 1,500 most variable surface proteins across MB subgroups revealed strong correlations between surface protein expression patterns and both MB subgroups and subtypes, highlighting the power of the surfaceome to capture MB intertumoral heterogeneity (Figure 1B).

**Figure 1.**
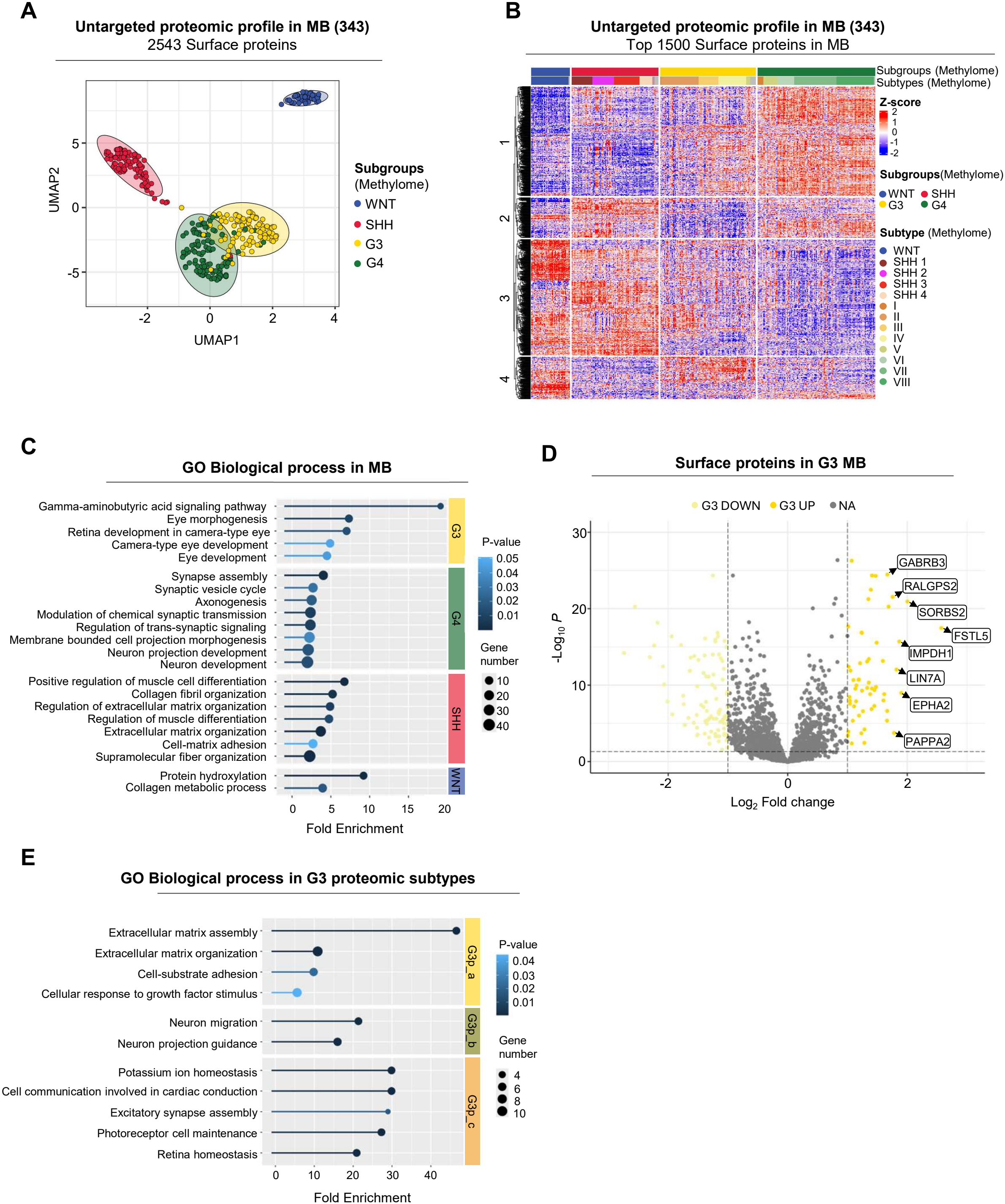
Characterization of surface-protein profiles in MB subgroups. (**A**) UMAP visualization based on the expression of 2,543 cell-surface proteins in the 343 fresh-frozen MB patient samples from our cohort, colored by methylome-defined subgroups. (**B**) Heatmap of the top 1,500 most variable surface proteins according to ANOVA test (p<10^-10^) across the methylome subgroups and subtypes in our MB patient cohort. Top color bars indicate medulloblastoma subgroups and subtypes. Surface proteins in red are overexpressed, and those in blue are downregulated. (**C**) Gene Ontology (GO) biological processes enrichment for subgroup-specific surface proteins. Dot plots show fold enrichment; color encodes adjusted *p*-value; dot size indicates gene count. (**D**) Volcano plots of differentially expressed surface proteins in G3 MB. Positive and negative Log2FoldChange indicates upregulated and downregulated genes, respectively, within each subgroup according to unpaired two-tailed Student’s *t*-test. (**E**) Gene Ontology (GO) biological processes enrichment for surface proteins differentially expressed in the different G3 proteomic subtypes. Dot plots show fold enrichment; color encodes adjusted *p*-value; dot size indicates gene count.

We then analyzed the surface proteins differentially expressed across the different subgroups. WNT tumors are characterized by high expression of target genes of the WNT-β-catenin pathway, such as Teneurin-3 or EPHA7 and by an enrichment uniquely enriched for protein hydroxylation and collagen metabolic processes (Figure 1C, Supplementary Figure 1D and Supplementary Table 1). In SHH tumors, enriched processes were related to extracellular matrix organization and cell adhesion, accompanied by a marked expression of EMILIN1, laminins, and collagens (Figure 1C, Supplementary Figure 1E and Supplementary Table 1). G4 tumors are characterized by a neuronal-like surfaceome with enrichment of processes related to axogenesis and neuron development. Interestingly, CA4, recently identified as a radiosensitization target in G3 tumors^23^ was found to be more specifically expressed in G4 within our cohort (Supplementary figure 1F and Supplementary Table 1). Lastly, G3 tumors were associated with visual system-related processes consistent with the photoreceptor-associated signature already observed in previous transcriptomic analyses (Figures 1C, D and Supplementary Table 1). G3 tumors also exhibited enhanced expression of proteins such as Follistatin-like protein 5 (FSTL5) and EPHA2, both associated to cell proliferation, signaling, and tumor progression. Notably, FSTL5 was previously linked to poor prognosis^13^ in G3-G4 MB, though its functional role in MB biology remains unexplored. To explore whether surfaceome analysis could also capture the biology underlying intragroup heterogeneity, we compared expression of surface proteins within G3 between proteomic subtypes G3p_a-c. This classification, based on protein levels, notably distinguishes subtypes within the G3 subgroup with distinct biological features. G3p_a contains tumors with high MYC levels and high fatty acid abundance, while G3p_b is characterized by MAPK and neuronal signaling enrichment, and G3p_c by a strong photoreceptor-related signature^12^. In line with this, surfaceome of G3p_b and G3p_c tumors is enriched for proteins associated, respectively, with neuronal and photoreceptor signatures (Figure 1E and Supplementary Table 2). As for G3p_a, the most aggressive subtype, we found an enrichment of surface proteins associated with extracellular matrix and cell-substrate adhesion (Figure 1E and Supplementary Table 2). Interestingly, TRIP6, a protein promoting cytoskeleton reorganization and cell invasiveness^24^, was found to be the most differentially expressed surface protein in G3p_a (Supplementary Figure 1G and Supplementary Table 2). Together, these observations may reflect higher migratory capacity of G3p_a tumor cells.

Overall, this unsupervised surfaceome-based clustering approach highlights subgroup- and subtype-specific surface protein landscapes, recapitulating biologically relevant programs previously identified through other omics approaches. Notably, among the most enriched secreted proteins in G3 MB, we identified FSTL5 as a potential therapeutic target. Its elevated expression in G3 tumors, together with prior associations with poor prognosis, underscores the relevance of further investigation into its functional role in MB biology.

### High expression of FSTL5 protein correlates with poor prognosis in G3 MB

Consistent with previous findings^13^, FSTL5 protein and RNA levels were significantly higher in G3 and, to a lesser extent, in G4 tumors (Figure 2A, Supplementary Figure 2A). To further characterize the expression of FSTL5 in MB, we then examined whether FSTL5 protein and RNA levels varied across the recently defined G3-G4 proteomic subtypes (G3p_a-c and G4p_a-c) ^12^. FSTL5 was found expressed in all subtypes, nevertheless its expression was higher in G3p_c (Figure 2B, Supplementary Figure 2B). Consistent with this observation, FSTL5 expression was also higher in tumors classified as subtype G3α^7^ (Supplementary Figure 2C), which is characterized by an enrichment of a photoreceptor-associated transcriptional program.

**Figure 2.**
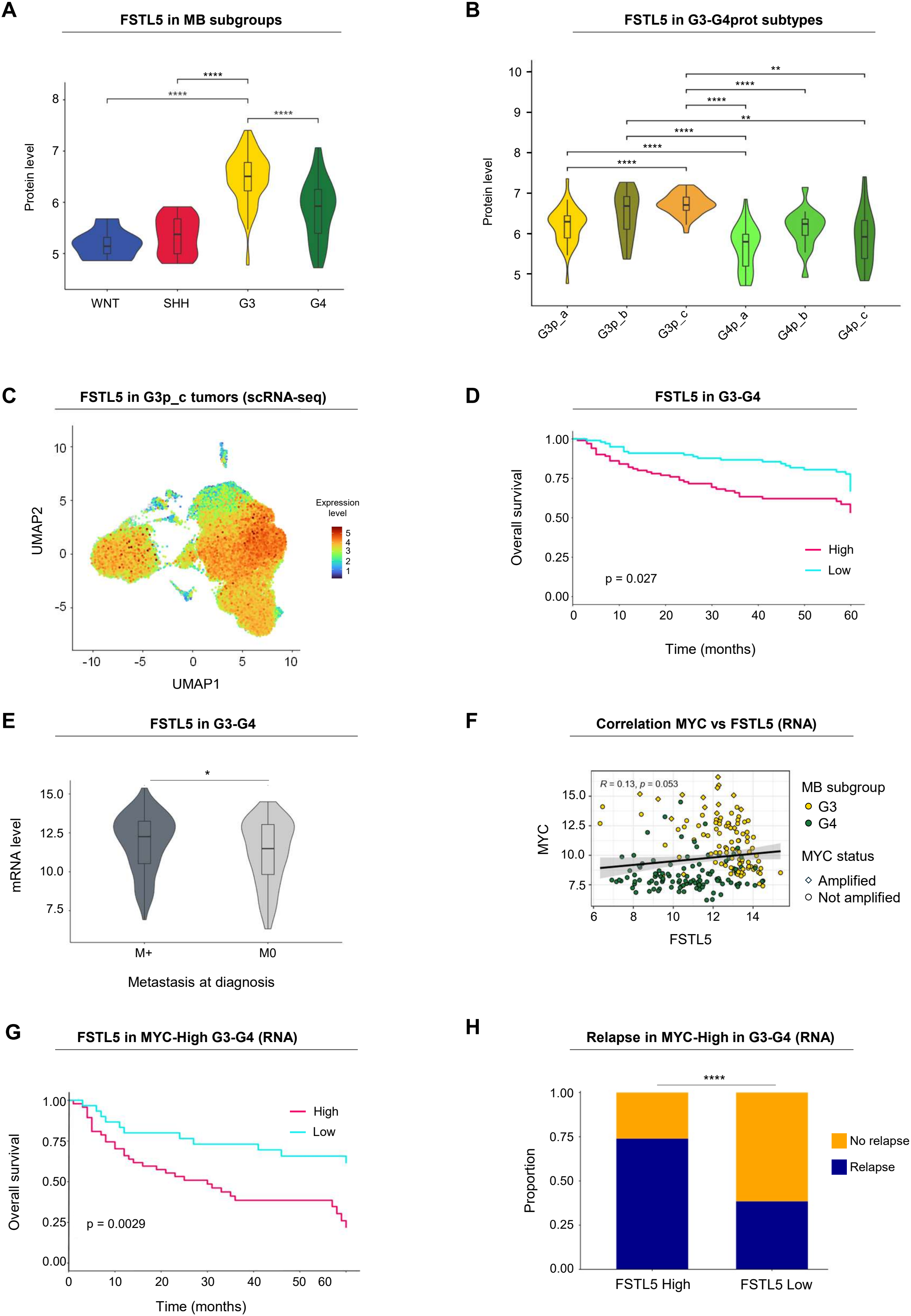
High expression of FSTL5 protein correlates with poor prognosis in G3 MB. (**A, B**) Violin plots of FSTL5 protein expression across MB subgroups (**A**) and G3/G4 proteomic subtypes (**B**). Statistical significance was calculated using unpaired Student’s *t*-test (*p < 0.05; **p < 0.01; ***p < 0.001; ****p < 0.0001). (**C**) UMAP feature plot showing *FSTL5* expression from single nucleus RNA-seq (snRNA-seq) of two G3p_c tumors. (**D**) Overall survival of G3-G4 patients, separated into high (n=110) or low (n=90) groups according to the mean expression of *FSTL5*. Statistical significance was calculated by log-rank test. (**E**) *FSTL5* expression in G3-G4 tumors showing metastasis (M+) or not (M0) at diagnosis. Statistical significance was calculated using unpaired Student’s *t*-test (*p<0.05) (**F**) Scatter plot summarizing the expression correlation between *FSTL5* and *MYC* mRNA. MB subgroups are indicated by color: G3 (yellow) and G4 (green). (**G**) Overall survival of G3-G4 MB patients with high *MYC* expression (according to mean expression), separated into high (n=48) or low (n=31) groups according to the mean expression of *FSTL5*. Statistical significance was calculated by log-rank test. (**H**) Relapse incidence in *MYC*-high G3-G4 tumors separated into *FSTL5-* high or low- groups. Statistical significance was calculated by χ^2^ test of independence between *FSTL5* high vs *FSTL5* low (χ= 7.3583; p-value= 0.006683).

In addition to this inter-tumoral heterogeneity in FSTL5 expression levels, we also investigated potential intra-tumoral heterogeneity. In this regard, we analyzed at the single-cell level two primary G3p_c patient tumors included in the COMICS cohort and that have then been analyzed previously by methylome, transcriptome and proteome. They both belong to G3 subtype IV and harbor high FSTL5 expression (Supplementary Figure 2D). As expected, these tumors possess cells with photoreceptor and unipolar brush cell transcriptomic signatures as described recently^25^. In addition, we identified in these tumors a cluster of cells characterized by ribosomal activity and protein elongation (Supplementary Figure 2E). Our analysis showed that FSTL5 is broadly expressed across almost all the tumor cells confirming it can be considered as a marker (Figure 2C).

FSTL5 has been previously reported as prognosis marker for G3-G4^13^. In addition, recent studies pinpoint the existence of a transcriptomic continuum between G3 and G4 tumors suggesting that they may originate from the same cell lineage^3,4^. Given this continuum and as FSTL5 is highly expressed in both G3 and G4 subgroups, we next evaluated its association with patient outcome in our MB cohort as well as in a previously published cohort focusing only on G3 and G4 tumors^7^. Across these tumors, patients with high *FSTL5* expression had significantly worse overall survival compared to those with low expression in both cohorts (Figure 2D, Supplementary Figure 2F). Moreover, G3-G4 MB patients with metastasis (M+) at diagnosis, known to be at higher risk, showed significantly higher *FSTL5* levels than non-metastatic cases (M0) (Figure 2E), further linking FSTL5 to disease aggressiveness.

As FSTL5 is more expressed in G3, which includes high-risk tumors with *MYC* amplification, we can envision that the prognostic value of *FSTL5* in G3-G4 may plausibly be linked to *MYC* expression. To test this hypothesis, we evaluated the correlation between FSTL5 and MYC expression in G3-G4 MBs using our cohort. As previously reported^13^, there was no correlation between *FSTL5* expression and the level of *MYC* or its amplification (Figure 2F), suggesting that the higher expression of *MYC* in G3 may not explain the poor prognosis associated with *FSTL5* expression.

To further explore the prognostic value of FSTL5 and its possible link with the oncogene MYC, we next focused our attention on G3-G4 tumors harboring high *MYC* expression. Strikingly, G3 and G4 MB patients with concomitant high expression of *MYC* and *FSTL5* displayed worse survival compared to those with high-*MYC* and low-*FSTL5*, indicating that *FSTL5* may further refine the prognostic value of *MYC* in identifying the most aggressive tumor subsets (Figure 2G and Supplementary Figure 2G). In line with this, high *FSTL5* expression within the *MYC*-high group was associated with a significantly higher incidence of relapse, whereas *MYC*-high patients with low *FSTL5* expression showed a reduced relapse rate (Figure 2H).

Overall, these findings validate the prognostic role of FSTL5 in G3-G4 MB, underscoring that the coexistence of high *FSTL5* and *MYC* expression marks a subset of tumors with particularly aggressive clinical behavior.

### FSTL5 is essential for proliferation *in vitro* and tumor growth *in vivo* in G3 MB

We next interrogated the role of FSTL5 in G3 MB *in vitro*. To this end, MB_G3_ cell lines and patient-derived xenograft models (PDXs) exhibiting high expression of *FSTL5* (Supplementary Figure 3A) were transduced with lentiviral vectors encoding short hairpin RNAs targeting *FSTL5* (sh*FSTL5*) or a non-targeting scrambled shRNA (shCTRL), as control. As expected, transduction of sh*FSTL5* resulted in a marked reduction of secreted FSTL5 protein levels in the culture supernatant of both D283-Med and MB002 cell lines (Supplementary Figure 3B). Cell viability was markedly reduced upon *FSTL5* knockdown in both MB002 and D283-Med (Figure 3A). To assess whether reduced cell viability was associated with decreased cell proliferation, we monitored the growth of MB_G3_ cell line D283-Med for 4 days following infection with sh*FSTL5* or shCTRL. Consistent with the viability defect, *FSTL5* knockdown strongly impaired D283-Med cell growth (Figure 3B). To rule out possible off-target effects, we performed a rescue experiment by transducing MB_G3_ cell line D283-Med with an *FSTL5*-overexpressing (*FSTL5* OE) or control (CTRL OE) vector in the presence of sh*FSTL5* or shCTRL. Remarkably, *FSTL5* overexpression not only restored the growth defect, but also increased proliferation beyond that of controls (Figure 3B). Immunoblot analyses confirmed FSTL5 modulation across all conditions (Supplementary Figure 3C).

**Figure 3.**
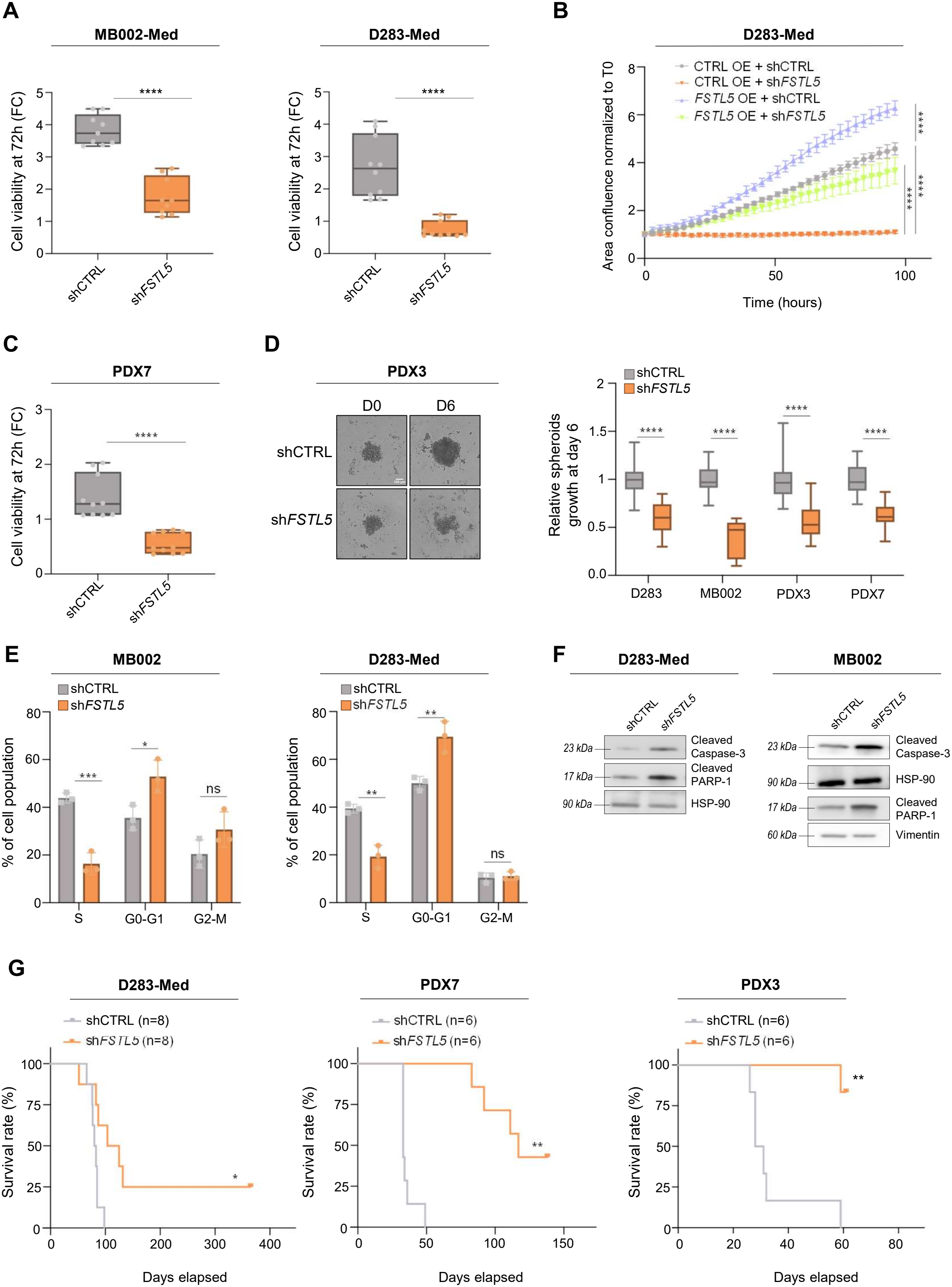
FSTL5 promotes proliferation and tumor growth in G3 medulloblastoma. (**A**) Boxplot showing cell viability at 72h measured using CellTiter-GLO 3D assay in MB002, and D283-Med previously transduced with either sh*FSTL5*, or shCTRL. Cell viability is expressed as fold change (FC) of the value at 72h relative to the mean T0 value of the corresponding biological replicate. Individual points represent technical replicates from three independent biological replicates. Statistical significance was determined by a two-tailed Mann-Whitney test (****p<0.0001) (**B**) Representative Incucyte proliferation assay in D283-Med first transduced with a vector allowing *FSTL5* overexpression (*FSTL5* OE) or a control vector (CTRL OE) for 72h, then transduced with indicated shRNAs for an additional 72h. Scans were acquired regularly every 3h starting from 3 days after the second transduction. Phase confluence measurements of each time point were normalized to the initial time point for each condition and expressed as ratios. Error bars represent ±SEM of technical replicates. Two-way ANOVA test with Dunnet’s *post hoc* test was applied at the final time point: shFSTL5 *vs* shCTRL; *FSTL5* OE *vs* CTRL OE; *FSTL5 OE*+sh*FSTL5 vs* CTRLOE+sh*FSTL5* (****p<0.0001) (**C**) Boxplot showing cell viability at 72h measured using CellTiter-GLO 3D assay in PDX7 previously transduced with either sh*FSTL5*, or shCTRL. Cell viability is expressed as fold change (FC) of the value at 72h relative to the mean T0 value of the corresponding biological replicate. Individual points represent technical replicates from three independent biological replicates. Statistical significance was determined by a two-tailed Mann-Whitney test (****p<0.0001). (**D**) *Left panel*: representative IncuCyte images of PDX3 spheroids at day 0 (D0) and D6 after seeding. Cells were transduced for 72h with shCTRL or sh*FSTL5* prior D0 (scale bar 100μm). *Right panel*: Boxplot of relative D283-Med, MB002, PDX3 and PDX7 spheroids growth at Day 6 as described above. Each spheroid area was measured over 6 days and normalized to the area of the corresponding spheroid at Day 0. D6/D0 ratio was normalized relative to control condition to obtain relative growth. Data are pooled from three independent biological experiments, and statistical significance was determined by two-way ANOVA with Sidak’s multiple comparison test, comparing shCTRL *vs* sh*FSTL5* within each cell line, (****p<0.0001). (**E**) Cell cycle FACS analysis by flow cytometry measuring EdU incorporation and FxCycle Violet labeling 72h after shRNAs transduction in MB002 and D283-Med cells. Histogram bars indicate the percentage of cells in each cell cycle phase relative to the parental cell population. Error bars show ±SD of three independent experiments. Unpaired two-tailed *t*-tests compare shCTRL *vs* sh*FSTL5* within each model (*p<0.05; **p<0.01; ****p<0.0001). (**F**) Western blot analysis of Cleaved-PARP1 and Cleaved-Caspase 3 in D283-Med and MB002 72h post-infection with the indicated shRNAs. HSP-90 and Vimentin were used as a loading control. (**G**) Kaplan-Meier survival curves of Nude (nu/nu) mice orthotopically injected with D283-Med (n=8/group), PDX7 (n=6/group), or PDX3 (n=6/group) cells previously transduced with shCTRL or sh*FSTL5*. Survival of mice was monitored over time. Statistical significance was determined by the log-rank (Mantel-Cox) test vs shCTRL group (*p<0.05; **p<0.01).

To further corroborate these findings, we confirmed reduced cell viability in PDX7 upon *FSTL5* knockdown (Figure 3C) and verified efficient *FSTL5* depletion by real-time qPCR (RT-qPCR) analysis (Supplementary Figure 3D). We then assessed the consequences of *FSTL5* knockdown on 3D spheroid growth using both MB_G3_ cell lines and G3 MB PDXs, as spheroids better recapitulate the tumor architecture found *in vivo*^26^. Accordingly, spheroid growth was significantly reduced upon *FSTL5* genetic depletion in D283-Med and MB002 cells, PDX3, and PDX7 (Figure 3D).

Given the observed reduction in viability and proliferation following *FSTL5*-knockdown, we next examined cell-cycle distribution. In both MB002 and D283-Med cell lines, *FSTL5* depletion led to a significant decrease in the percentage of cells in S-phase, accompanied by a corresponding increase in the proportion of cells in the G0/G1 phase compared with control cells (Figure 3E and Supplementary Figure 3E). This was associated with increased apoptosis, reflected by PARP1 and Caspase-3 cleavage following *FSTL5* knockdown in both cell lines (Figure 3F).

Given the *in vitro* effect of *FSTL5* knockdown, we envisioned that loss of *FSTL5* could impair tumor growth *in vivo*. To test this, we employed an orthotopic mouse model, in which MB_G3_ cell line D283-Med and G3 PDXs (PDX7 and PDX3) transduced with either sh*FSTL5* or shCTRL vectors (Supplementary Figure 3F), were injected into the cerebellum of Nude/Nude (nu/nu) mice. As shown in Figure 3G, *FSTL5* depletion significantly increased overall survival compared to control group. Notably, a subset of mice injected with *FSTL5*-knockdown cells failed to develop detectable tumors throughout the observation period.

Overall, these data identify FSTL5 as a key driver of G3 MB tumor growth, promoting cell survival and proliferation.

### FSTL5 regulates a photoreceptor-associated transcriptional program in G3 MB

To characterize the mechanism underpinning the role of FSTL5 observed on G3 MB growth, we assessed global transcriptomic changes following *FSTL5* knockdown. To this aim, we performed bulk RNA-sequencing (RNA-seq) analysis of D283-Med cell line 72h post-infection with either sh*FSTL5* or shCTRL. Differential gene expression analysis using DeSeq2 identified transcripts significantly (p-value <0,05) downregulated following *FSTL5* depletion (log_2_(fold change) < -1). Next, to gain insights into the biological processes affected by *FSTL5* modulation, Gene Ontology (GO) enrichment analysis was performed and showed enrichment of visual system-related processes, including retina, eye and camera-type development, along with axon guidance and actomyosin structure organization (Figure 4A). Consistently, GSEA performed on RNA-seq matrix showed that gene sets associated with photoreceptor cell maintenance, retina homeostasis, and embryonic eye morphogenesis were enriched in shCTRL cells relative to sh*FSTL5* (Supplementary Figure 4A). Accordingly, transcription factor activity inference^27^ using differentially expressed genes from our RNA-seq data showed that activity of retina-related transcription factors is affected by *FSTL5* knockdown (Figure 4B).Together, these findings indicate that *FSTL5* knockdown downregulates programs governing photoreceptor and retinal identity and structure in MB_G3_ cells.

**Figure 4.**
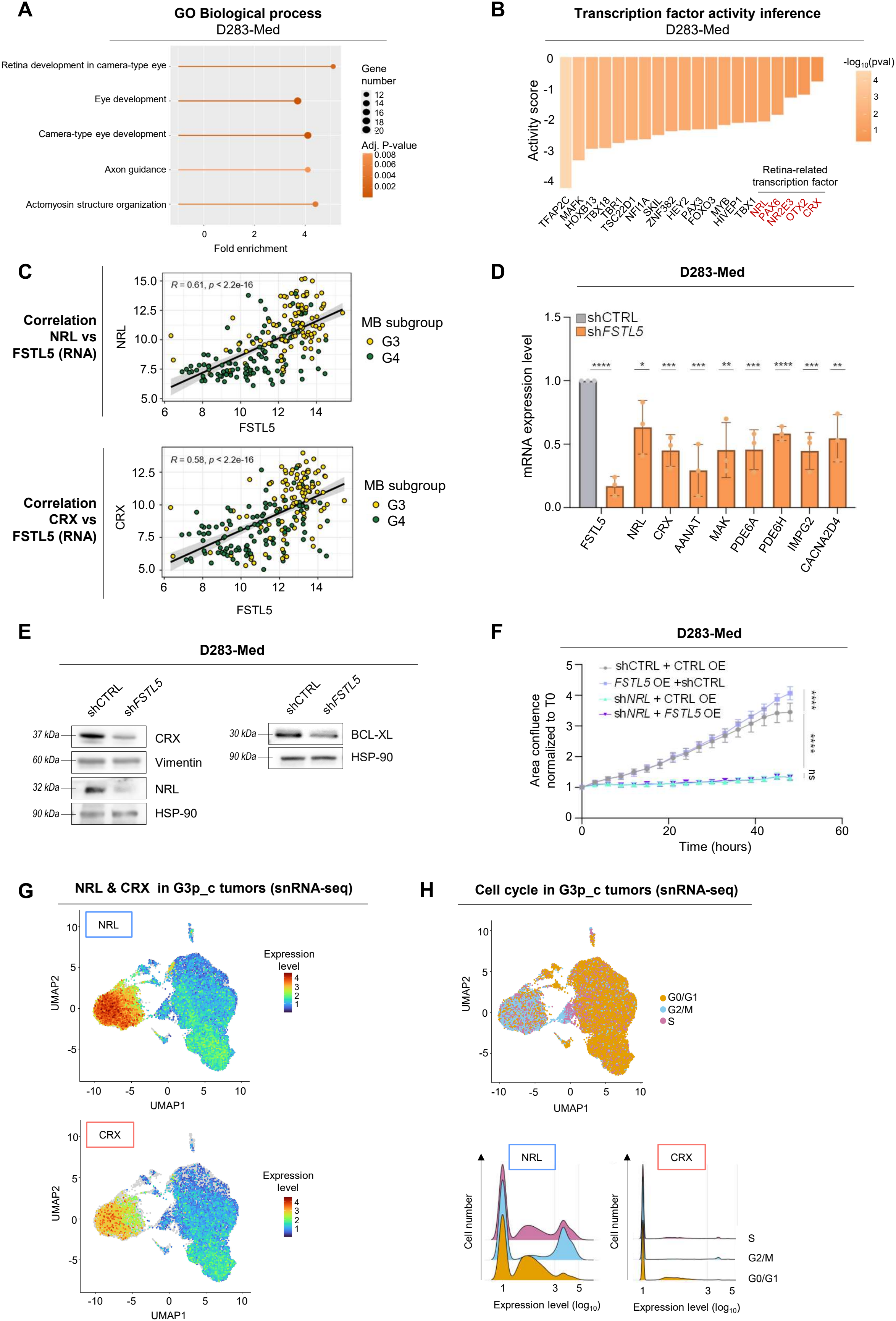
FSTL5 regulates a photoreceptor-associated transcriptional program in G3 medulloblastoma. (**A**) GO biological process enrichment analysis of genes differentially expressed (adjusted p-value <0.05) in D283-Med cells 72h post-infection infection with sh*FSTL5*, or shCTRL. The panel represent terms enriched among genes downregulated upon *FSTL5* knockdown (log₂(FC) <-1). Dot size indicates gene count, and color intensity reflects adjusted p-value. (**B**) Transcription-factor activity inference (decoupleR) applied to RNA-seq data from *FSTL5* knockdown (sh*FSTL5*). Bars display inferred activity scores for top regulators downregulated in sh*FSTL5*. Bars are colored according to -log_10_(pval). (**C**) Scatter plot showing cohort-wide RNA expression correlations (Pearson method) of *NRL vs FSTL5* (top) and *CRX vs FSTL5* (bottom). MB subgroups are indicated by color: G3 (yellow) and G4 (green). (**D**) RT-qPCR for *FSTL5, NRL, CRX, AANAT, MAK, PDE6A, PDE6H, IMPG2*, and *CACNA2D4* expression in D283-Med cells following *FSTL5* knockdown relative to shCTRL. Data were normalized to the endogenous housekeeping gene *GAPDH* and expressed as fold change *vs* control. Values are mean ± SD of 3 independent experiments. Multiple unpaired two-tailed *t*-tests were used to compare shCTRL *vs* sh*FSTL5* for each target. (*p<0.05; **p<0.01; ***p<0.001; ****p<0.0001). (**E**) Western blots analysis of CRX, NRL, and BCL-XL levels in D283-Med 72h after *FSTL5* knockdown (sh*FSTL5*). Vimentin was used as loading for CRX and NRL, while HSP-90 for BCL-XL. (**F**) Representative IncuCyte proliferation assay in D283-Med first transduced with *FSTL5* overexpression (*FSTL5* OE) or a control vector (CTRL OE) for 72h, then infected with indicated shRNAs for an additional 72h. Scans were acquired regularly every 3h starting from 3 days after the second transduction. Phase confluence measurements of each time point were normalized to the initial time point for each condition and expressed as ratios. Error bars represent ±SEM of technical replicates. Two-way ANOVA test with Dunnet’s *post hoc* test was applied at the final time point: *FSTL5* OE *vs* CTRL OE and sh*NRL vs* shCTRL; ns *FSTL5* OE+sh*NRL vs* CTRL OE+sh*NRL (*\*\*\*\*p< 0.0001). (**G**) UMAP feature plots showing NRL (top) and CRX (bottom) expression from single nucleus RNA-seq (snRNA-seq) of two G3p_c tumors. (**H**) Cell cycle analysis of G3p_c tumor cells by single nucleus RNA-seq (snRNA-seq). *Top*: UMAP projection of tumor cells colored by inferred cell cycle phase (G1, orange; G2/M, blue; S, magenta). *Bottom*: Ridge plots showing the distribution of cells assigned to each cell-cycle phase as a function of NRL and CRX expression level.

Whilst there has been no reported interaction between FSTL5 and the photoreceptor transcriptional program in the MB context, our data and previous transcriptomic analyses show that a subset of G3-G4 MBs expresses a photoreceptor-like signature, absent in the normal cerebellum but well characterized in the retina^7–9^. Within this program, two transcription factors (TFs), *NRL* and *CRX*, which are master regulators of photoreceptor development^28^, have been described as essential for tumor persistence and maintenance in a subset of G3 MBs, notably by promoting Bcl-XL and Cyclin D2 expression^11^. Interestingly, in our MB patient cohort, we observed that *NRL* and *CRX* expression levels were strongly correlated with *FSTL5* expression in G3-G4 MBs (Figure 4C). In line with this, transcription factor activity inference analysis using genes differentially expressed between G3-G4 tumors stratified by FSTL5 expression levels, revealed that *NRL* and *CRX* showed among the highest inferred activities in *FSTL5*-high tumors. Other photoreceptors-associated transcription factors, such as *NR2E3*, also displayed high activity in the *FSTL5*-high group (Supplementary Figure 4B), underscoring a potential regulatory association between FSTL5 and retinal-related transcriptional programs.

We next sought to validate the expression of identified retina-associated genes in D283-Med cell line and PDX7 upon *FSTL5* depletion. Retinal genes (including *AANAT*, *MAK, PDE6H*, *IMPG2*, and *CACNA2D4*) were significantly downregulated at the mRNA level in both models (Figure 4D and Supplementary figure 4C). The concomitant downregulation of *CRX* and *NRL*, following *FSTL5* knockdown, at both mRNA (Figure 4D) and protein levels (Figure 4E) in the D283-Med cells, further supports a role for FSTL5 in modulating a retinal-like transcriptional program in G3 MB. Interestingly, *FSTL5* knockdown, led to a reduction in BCL-XL expression, an anti-apoptotic factor and reported NRL target in G3 MB^11^ (Figure 4E). This latter supports the notion that *FSTL5* loss contributes to the attenuation of the *NRL*-driven program and suggests that reduction of BCL-XL expression could promote apoptosis following *FSTL5* knockdown.

To assess the functional link between FSTL5 and NRL, we performed proliferation assays in D283-Med cells transduced with sh*NRL* alone *or* in combination with *FSTL5* overexpression (FSTL5 OE) (Supplementary Figure 4D), monitoring cell confluence over 4 days. *FSTL5* overexpression increased area confluence over time comparably to control, confirming its effect in promoting tumor growth. However, combining *FSTL5* overexpression with sh*NRL* impaired proliferation (Figure 4F), suggesting that NRL activity is indispensable downstream of FSTL5 and that the pro-proliferative function of FSTL5 is contingent on an intact NRL transcriptional program.

We next asked whether the NRL/CRX-transcriptional program reflects a distinct subpopulation within patient tumors. To this end, we analyzed scRNA-seq data from G3p_c tumors, and we found that NRL and CRX were expressed in the photoreceptor cluster but that their expression is even higher within the ribosomal active cluster (Figure 4G). Transcription factor activity inference using decoupleR tool shows that NRL and CRX are active in this cluster (Supplementary Figure 4E). Consistently, expression of the NRL target genes *BCL2L1* (encoding BCL-XL) and *CCND2* were similarly enriched within the same cluster (Supplementary Figure 4F). Given the previously reported effect of NRL on G3 cell proliferation^11^, we analyzed whether this cluster reflects a distinct proliferative state. We then overlayed inferred cell cycle phase onto the same UMAP, which showed that, the NRL/CRX enriched cluster, contained a mixed population of G1, S and G2/M phase cells, with a higher proportion of cycling (S/G2M) cells compared to the cluster with low NRL/CRX expression, which is almost uniformly composed of G1-phase cells (Figure 4H). Cell distribution based in NRL and CRX expression further showed that cells with elevated NRL and CRX expression are mainly in the S and G2/M phases (Figure 4H). Together, these findings indicate that the NRL/CRX-associated population identified in patient tumors corresponds to a proliferative cell state, raising the possibility that these transcription factors support an actively cycling cell population, consistent with its role in proliferation observed *in vitro*.

Collectively, these results suggest that FSTL5 promotes G3 MB growth by regulating *NRL* and *CRX* expression, which in turn activate a downstream gene network that sustains the photoreceptor-associated transcriptional program and tumor growth.

### FSTL5 contributes to photoreceptor development in the vertebrate retina

To further investigate the link between FSTL5 and photoreceptor-related program, we sought to examine the physiological expression of FSTL5. Consultation of the Human Protein Atlas revealed that in humans FSTL5 is physiologically expressed in the cerebellum, consistent with its involvement in MB, but also at a higher level in the retina. RNA-seq data from the eye and other tissues have been processed in a consistent bioinformatic workflow as part of the eyeIntegration project^29^ to allow comparison of gene expression between different tissues. We therefore collected data from this dataset to analyze *FSTL5* expression which confirmed that in adults, *FSTL5* is expressed at a higher level in the retina compared to the cerebellum and the cerebrum (Figure 5A).

**Figure 5.**
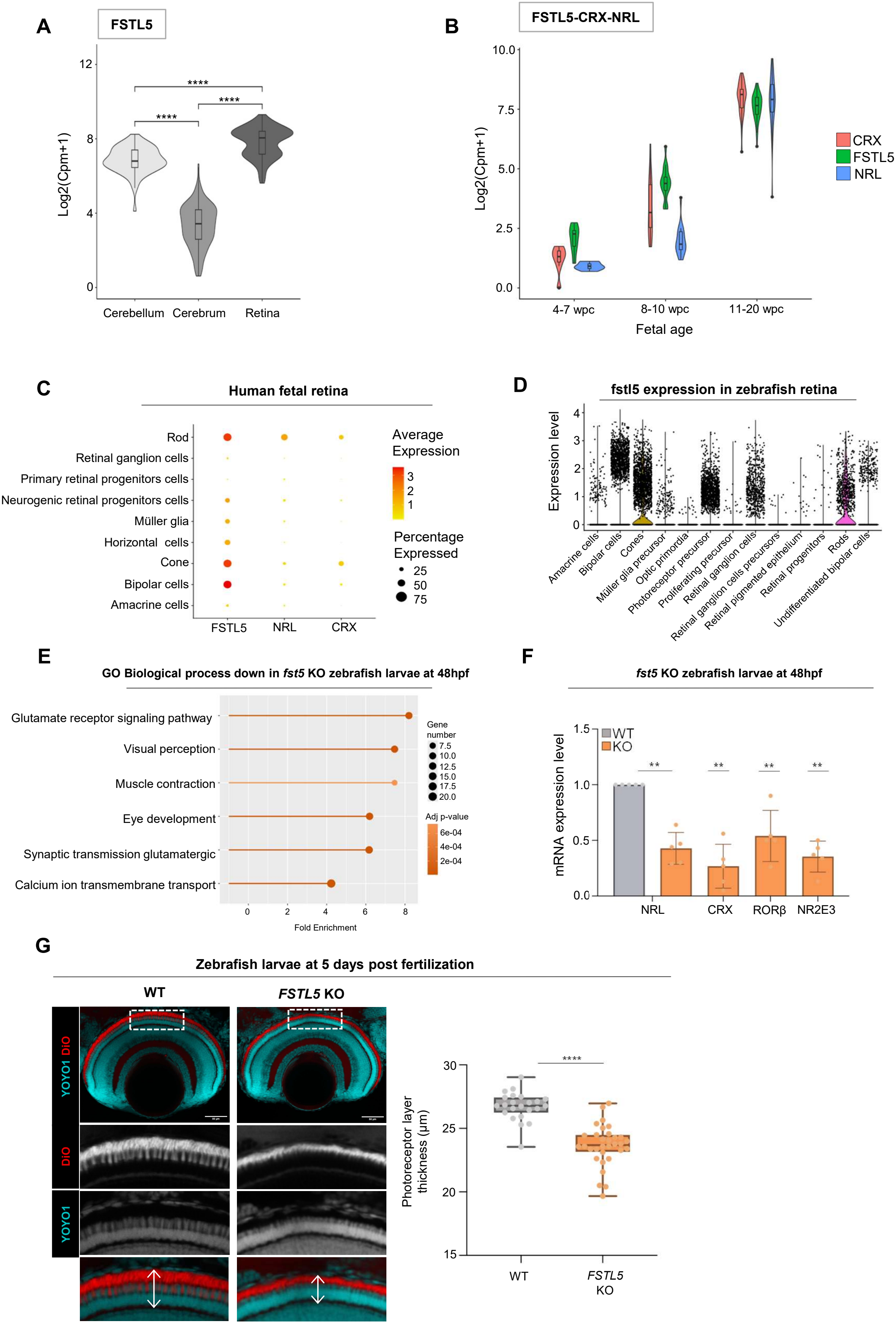
FSTL5 is expressed in the retina where it plays a physiological role. (**A, B**) RNA sequencing data processed through the eyeIntegration atlas. (**A**) Violin plot of *FSTL5* RNA expression across adult cerebellum, cerebrum, and retina. Results are expressed as Log_2_(Cpm+1) and brackets indicate pairwise tests with p-values ****p<0.0001. (**B**) RNA expression of *CRX* (red), *FSTL5* (green), and *NRL* (blue) in human fetal retina across 4-7, 8-10, and 11-20-weeks post conception (wpc). Results are expressed as Log_2_(Cpm+1). (**C**) Dot plot of *FSTL5*, *NRL* and *CRX* expression across major retinal classes identified in a publicly available scRNA-seq dataset of human fetal retina^31^. Dot size indicates the percentage of cells in a class expressing the gene; color encodes average normalized expression. (**D**) Violin plots of *fstl5* expression across retinal cell populations in the eye of zebrafish larvae from 14 to 120 hours post fertilization (hpf) using publicly available scRNA-seq dataset^33^. (**E**) GO biological process enrichment analysis of genes differentially expressed (adjusted p-value<0.05) between *fstl5* KO and WT zebrafish larvae at 48 hours post-fertilization (hpf). The panel represents terms enriched among genes downregulated in *fstl5* KO larvae (log₂(FC) < -1). Dot size indicates gene count and color intensity reflects adjusted p-value. (**F**) RT-qPCR for *NRL, CRX, NR2E3* and *RORβ* expression in *fstl5* KO and WT zebrafish larvae at 48 hours post-fertilization (hpf). Data were normalized to the endogenous housekeeping gene *β-actin* and expressed as fold change *vs* control. Values are mean ± SD of five independent experiments. Statistical significance was determined by Mann-Whitney test (**p<0.01). (**G**) *Left panel*: Representative images of whole-mount staining of 5 days post fertilization (dpf) zebrafish larvae. YOYO-1 (blue) labels nuclei, highlighting neuronal/photoreceptors cell bodies; DiO dye (red) accumulates in photoreceptors membrane stacks of the outer segment. Arrows mark the zebrafish photoreceptor layer. *Right panel:* boxplot quantifying photoreceptor layer thickness in WT *vs fstl5* KO. Statistical comparison used two-tailed Mann-Whitney test, ****p<0.0001.

Given that FSTL5 controls the expression of photoreceptor-specific genes in MB through the regulation of *NRL* and *CRX*, we then investigated whether *FSTL5* is expressed during retinal development coinciding with the onset of *NRL* and *CRX* expression that promotes photoreceptor differentiation. RNA-seq data obtained from human fetal samples and processed in the eyeIntegration project were analyzed. The data revealed that *FSTL5* is expressed at higher levels than *NRL* and *CRX* during early developmental stages particularly at 8-10 weeks post-conception (wpc) prior to the photoreceptor differentiation, which begins at 12wpc^30^. During these latter stages, the expression of *FSTL5*, as well as that of *NRL* and *CRX*, is greatly increased (Figure 5B), suggesting that FSTL5 may be part of the photoreceptor differentiation process. Interestingly, by analyzing publicly available scRNA-seq data from human fetal retina samples from 8 to 24wpc^31^ (Supplementary Figure 5B), we found that *FSTL5* is expressed in differentiated rod and cone photoreceptors but also in their progenitors, the neurogenic retinal progenitor cells (NRPC), where *NRL* and *CRX* are almost absent (Figure 5C). This suggests that during retinal development, FSTL5 is expressed at an earlier differentiation step than NRL and CRX and could then contribute to photoreceptor differentiation by promoting the expression of these transcription factors.

The importance of FSTL5 in the retina is further supported by the fact that FSTL5 expression in this tissue is conserved in vertebrates. Indeed, consultation of Bgee (https://www.bgee.org/), a database for retrieval and comparison of gene expression patterns across multiple animal species^32^, revealed that *FSTL5* is expressed in the CNS of all vertebrates found in the database (41 species). Among these species, eye-specific expression data are available for 14 of them, and they all display *FSTL5* expression in this organ. These species notably include mouse and zebrafish (Supplementary Figure 5A). Analysis of scRNA-seq from the eye of zebrafish larvae aged from 14 to 120 hours post-fertilization (hpf) using available data from Daniocell^33,34^ (Supplementary Figure 5C) showed that, as in human, *FSTL5* is expressed in photoreceptors as well as in bipolar cells but also in photoreceptor progenitors suggesting a conserved role for FSTL5 in retina development (Figure 5D).

To further examine this hypothesis, we took advantage of the fact that the zebrafish retina is anatomically and functionally similar to that of humans^35^ and generated a *fstl5 KO* zebrafish line. RNA sequencing of larvae at 48hpf, when photoreceptors begin to differentiate^36^, revealed that *fstl5* KO is associated with a down-regulation of genes related to visual perception and eye development (Figure 5E). RT-qPCR performed on larvae at 48hpf showed that the key transcription factors involved in photoreceptor differentiation are downregulated in *fstl5* KO zebrafish (Figure 5F). At 5 days post-fertilization, when the retina is fully developed, larvae were stained with YOYO-1 and DiO to analyze the organization of the retina. YOYO-1 labels nuclei, enabling visualization of neuron and photoreceptor cell bodies, while the lipophilic dye DiO preferentially accumulates in membrane stacks within photoreceptor segments^37^. In wild-type (WT) larvae, the photoreceptor cell bodies and segments were organized in a brush-like manner (Figure 5G). In contrast, *fstl5* KO larvae exhibited a disrupted organization, with a profound reduction in the thickness of the layer formed by the photoreceptors (Figure 5G). Taken together, these results indicate that FSTL5 plays a physiological role in the retina, where it seems to control photoreceptor development and the structural integrity of normal retinal architecture.

### Activin signaling promotes tumor growth through NRL and CRX expression in G3 MB

Having uncovered a role for FSTL5 in regulating NRL/CRX-mediated photoreceptor program during both normal retinal development and G3 MB tumorigenesis, we next sought to dissect the molecular mechanism by which FSTL5 regulates *NRL* and *CRX* expression. In this context, we explored upstream signaling pathways through which FSTL5 might exert its function in G3 MB. Whilst there has been no reported interaction between FSTL5 and TGF-β family members, Follistatin-like proteins are known to bind Activins and BMPs. Given that Activin A promotes photoreceptor differentiation^38^, and Activin B supports G3 MB growth^39^, we hypothesized that FSTL5 may exert its effects by regulating Activin signaling. To test this hypothesis, we first investigated whether Activin signaling contributes to G3 MB cell growth through NRL/CRX axis, in a manner analogous to FSTL5.

By investigating the expression of Activin signaling pathway components (Activin receptors and SMADs effectors) at the single-cell level in G3p_c tumors, we found that these genes required for pathway activation and signal transduction are mainly found in the cluster of proliferative cells expressing NRL and CRX (Figure 6A and Supplementary Figure 6A). Consistently, SMADs activity inferred by decoupleR was much higher in these cells supporting a role for Activin signaling in MB growth via NRL and CRX (Figure 6B).

**Figure 6.**
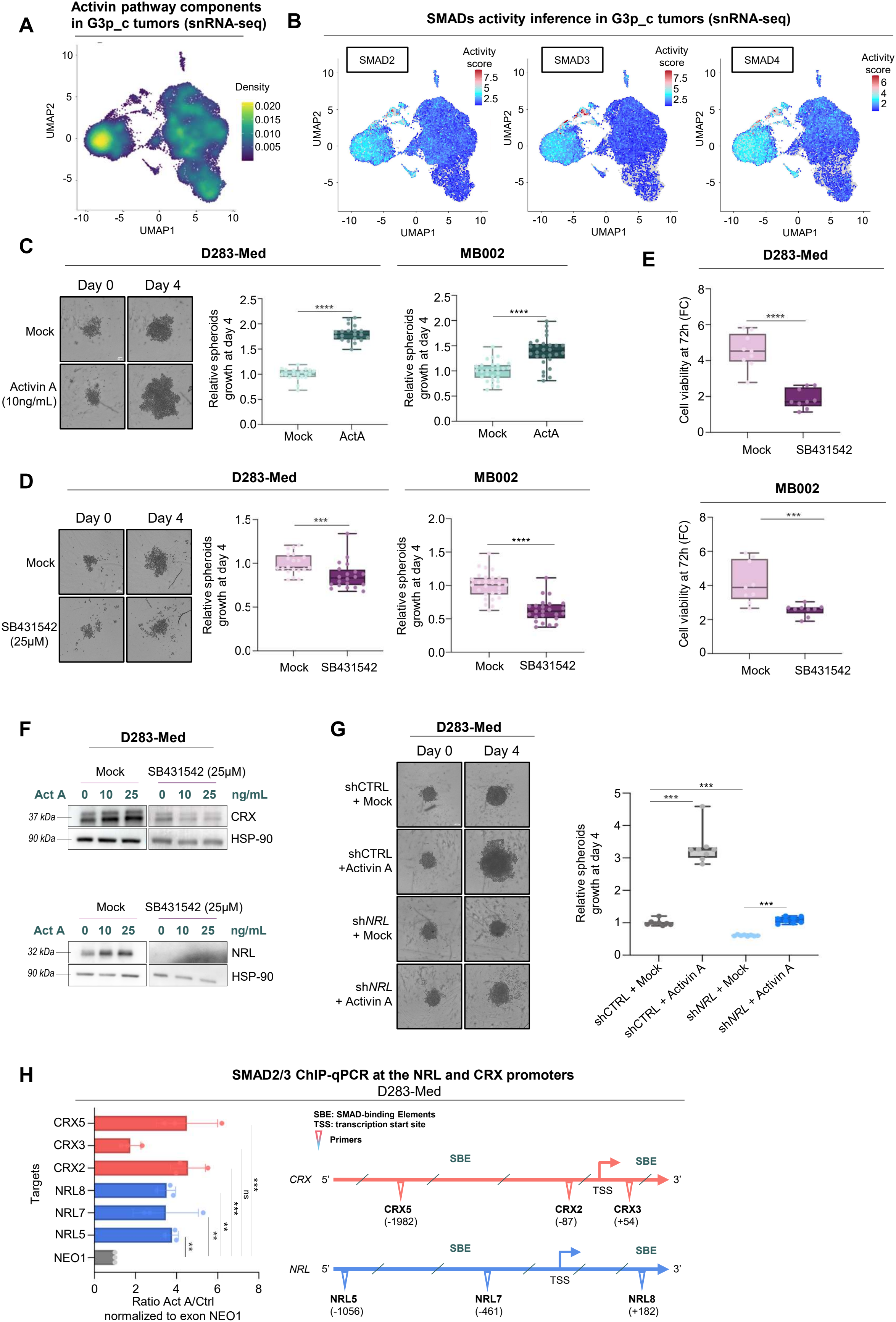
Activin signaling regulates NRL and CRX expression. (**A**) UMAP density plot showing the density of expression score of Activin pathway components (Activin receptors and SMADs effectors) in snRNA-seq. (**B**) UMAP feature plot showing the inferred activity of SMAD2, SMAD3 and SMAD4 using decoupleR tool on single nucleus RNA-seq (snRNA-seq) of two G3p_c tumors. (**C**) *Left panel*: Representative IncuCyte images of D283-Med spheroids at Day 0 and Day 4 of Activin A treatment at 10ng/mL (scale bar 100μm). *Right panel*: Boxplot of relative D283-Med and MB002 spheroids growth at Day 4 after mock (light blue) or Activin A (ActA, green) treatment. Each spheroid area was measured over 4 days and normalized to the area of the corresponding spheroid at Day 0. D4/D0 ratio was normalized relative to control condition to obtain relative growth. Data are pooled from three independent with dots representing technical replicates, and statistical significance was determined by Mann-Whitney test, (****p<0.0001). (**D**) *Left panel*: Representative IncuCyte images of D283-Med spheroids at Day 0 and Day 4 of SB431542 treatment at 25µM (scale bar 100μm). *Right panel*: Boxplot of relative D283-Med and MB002 spheroids growth at Day 4 after mock (light pink) or SB431542 (purple) treatment. Each spheroid area was measured over 4 days and normalized to the area of the corresponding spheroid at Day 0. D4/D0 ratio was normalized relative to control condition to obtain relative growth. Data are pooled from three independent biological experiments, with dots representing technical replicates, and statistical significance was determined by Mann-Whitney test (****p<0.0001). (**E**) Boxplot showing cell viability, measured using CellTiter-GLO 3D assay, in D283-Med (top) and MB002 (bottom) treated with mock (light pink) or SB431542 at 25µM (purple) for 72h. Cell viability is expressed as fold change (FC) of the value at 72h relative to the mean T0 value of the corresponding biological replicate. Individual points represent technical replicates from three independent biological replicates. Statistical significance was determined by a two-tailed Mann-Whitney test (***p<0.001, ****p<0.0001). (**F**) Western blot analysis of CRX and NRL in D283-Med cells pre-treated with mock or SB431542 (25μM) for 1h and then co-treated with Activin A (10 or 25ng/mL) and SB431542 (25μM) or mock for 24h. HSP-90 was used as loading control. (**G**) *Left panel*: Representative IncuCyte images of spheroids from D283-Med cells transduced with shCTRL or sh*NRL* at Day 0 and Day 4 of Activin A treatment at 10ng/mL (scale bar 100μm). *Right panel*: Boxplot of relative D283-Med spheroids growth at Day 4 after mock or Activin A treatment. Cells used for spheroids were previously transduced with shCTRL or sh*NRL.* Each spheroid area was measured over 4 days and normalized to the area of the corresponding spheroid at Day 0. D4/D0 ratio was normalized relative to control condition to obtain relative growth. Data are pooled from three independent biological experiments, with dots representing technical replicates, Statistical comparison was performed using two-way ANOVA with Sidak’s multiple comparisons test among shCTRL + Mock *vs* shCTRL+Activin A, shCTRL+Mock *vs* sh*NRL*+Mock, and sh*NRL*+Mock *vs* sh*NRL*+Activin A: ***p<0.001. (**H**) Representative ChIP-qPCR analysis of SMAD2/3 binding on NRL and CRX promoters. *Left panel*: SMAD2/3 ChIP-qPCR was performed on D283-Med cells treated with mock or Activin A (10ng/mL) for 1h. For each target the ratio between Activin A and mock treatment was normalized to the mean of the ratio for the negative control target NEO1. Values are mean ± SD of three technical replicates Two-way ANOVA analysis was used for gene-wise comparisons: ***p<0.001; *Right panel*: Schematic map showing the position of the potential SMAD-Binding Elements (SBE) on NRL and CRX promoters.

We then assessed whether Activin signaling contributes to G3 MB cell proliferation in MB_G3_ cell lines that exhibit high levels of *FSTL5*. We first confirmed the response of D283-Med cells to Activin treatment. As previously reported SMAD2 phosphorylation (p-SMAD2) increased following Activin B stimulation^39^. Interestingly, we found that Activin A was also effective and produced a clear dose-response, whereas Activin B elevated p-SMAD2 above baseline but showed little additional increase between the two tested doses (Supplementary Figure 6B). These data confirm engagement of the Activin/SMAD2 axis in G3 MB as previously shown^39^, and suggest greater potency or dynamic range for Activin A versus Activin B. In addition, we confirmed that Activin B treatment increased growth of D283-Med cells (Supplementary Figure 6C). Moreover, D283-Med spheroids treated with Activin A similarly exhibited enhanced growth over 4 days compared with untreated controls (Figure 6C). Consistently, MB002 also displayed increased spheroid growth and cell viability following Activin A treatment (Figure 6C and Supplementary Figure 6D). We then examined the consequences of pharmacological inhibition of Activin pathway on G3 MB cell proliferation. For this purpose, D283-Med and MB002 cell lines and corresponding spheroids were treated with SB431542, a selective inhibitor of type I TGF-β superfamily receptors (ALK-4, ALK-5, and ALK-7) that binds Activin ligands and inhibits Smad2/3 phosphorylation (Supplementary Figure 6E). This inhibitor was previously reported to decrease D283-Med cells proliferation^39^ and we confirmed this effect on spheroid growth of D283-Med and MB002 cells (Figure 6D) Consistent with the effect of Activin, SB431542 treatment also led to reduced cell viability in both D283-Med and MB002 (Figure 6E), confirming the key role for Activins to sustain G3 tumorigenesis.

We next analyzed the effect of Activin treatment at the molecular level. To determine whether Activin A and B influence the expression of the photoreceptor transcription factors NRL and CRX, we treated D283-Med and MB002 cells with Activin A or Activin B for 24h. Notably, this treatment led to an increase in CRX and NRL protein levels (Figure 6F and Supplementary Figure 6F, G). By contrast, inhibition of the Activin pathway partially reduced CRX levels compared to the untreated basal condition (Figure 6F and Supplementary Figure 6G), whereas NRL expression was completely abrogated (Figure 6F and Supplementary Figure 6G). Co-treatment with Activin A and SB431542 prevented Activin A from inducing NRL and CRX protein expression, regardless of the dose used, confirming the specificity of the response to Activin signaling (Figure 6E).

To determine whether the pro-proliferative effect of Activin A requires NRL, we performed proliferation assays in D283-Med spheroids transduced with shCTRL or sh*NRL*, treated with Activin A or mock. Consistent with our previous results, Activin A markedly increased spheroids growth in shCTRL cells over 4 days compared to mock-treated controls (Figure 6G), whereas sh*NRL* spheroids showed reduced growth compared to shCTRL. Although Activin A produced a small increase in growth sh*NRL* spheroid, the effect of Activin was greatly reduced compared to shCTRL condition. These results indicate that NRL is required downstream of Activin signaling to sustain the proliferative response in G3 MB.

We then explored whether NRL and CRX are directly regulated by SMAD2/3, the transcription factors through which Activin signals. SMAD2/3 are known to bind SMAD-binding elements (SBEs) composed of different reported consensus sequences^40^. Whilst there have been no validated SMAD2/3 binding sites within the human NRL or CRX promoter, Activin A increases SMAD2/3 occupancy within the *Crx* promoter in mouse retinal stem cells^38^. Combining research for putative SBE consensus sequences in NRL and CRX promoters with analysis of ReMap database^41^ we identified several regions of the promoters where SMAD2/3 may bind the chromatin. We then performed chromatin immunoprecipitation (ChIP) with an anti-SMAD2/3 antibody using the D283-Med cell line treated with Activin A or control, followed by a qPCR (ChIP-qPCR) using primer pairs flanking predicted SBEs at three positions across each promoter: for CRX at -1982 bp (CRX5), -82bp (CRX2) and +54 bp (CRX3) relative to the transcription starting site (TSS); and for NRL at -1056 bp (NRL5), at -461 bp (NRL7) and at +183 bp (NRL8) relative to TSS (Figure 6H). Enrichment at each site was then normalized to a control exonic region (NEO1). Activin A treatment significantly increased SMAD2/3 occupancy at all tested regions of both CRX and NRL promoters relative to control, except for CRX3 site, which showed no significant enrichment (Figure 6H). These results indicate that Activin A induces direct binding of SMAD2/3 to multiple regulatory regions within both the CRX and NRL promoters.

Overall, these findings indicate that Activin stimulation promotes G3 MB proliferation and regulates NRL and, to a lesser extent, CRX expression, raising the possibility that FSTL5 may influence NRL and CRX expression by modulating the Activin/SMAD2 pathway.

### FSTL5 modulates the Activin/SMAD2 pathway to regulate NRL and CRX

Given our findings that FSTL5 regulates NRL and CRX expression, and the evidence that these two transcription factors can also be regulated by Activin signaling, we hypothesized that FSTL5 may act upstream of the Activin pathway.

To explore this possibility, we first assessed the clinical relevance of Activin signaling in the context of FSTL5 expression by analyzing the overall survival in our G3 and G4 MB patient cohort. Stratification based on the expression of *FSTL5* and *INHBA*, the gene encoding Activin A, revealed that patients with high expression of *FSTL5* and *INHBA* had significantly poorer overall survival, whereas those with low expression of both genes exhibited better prognosis (Figure 7A). These data suggest a cooperation between FSTL5 and Activin A in aggressive disease behavior. Prompted by this clinical association, we next sought to investigate whether FSTL5 modulates the canonical Activin pathway by quantifying p-SMAD2 protein levels. In D283-Med cells, *FSTL5* knockdown led to a pronounced reduction in basal p-SMAD2/3, indicating a signaling defect, without changes in total SMAD2/3 (Figure 7B). To determine whether this dampened signaling translated into a functional loss of responsiveness to Activin A, we treated *FSTL5-*depleted D283-Med and MB002 cells with recombinant Activin A and monitored spheroid growth over 4 days (Figure 7C). In line with previous results, Activin A stimulation significantly increased spheroid growth in control condition in both cell lines, further sustaining its growth-promoting role. In contrast, this response was completely abolished in *FSTL5-*depleted cells, which showed no significant difference in spheroid growth between control and Activin A-treated conditions. Similarly, in MB002, whereas Activin A treatment increased cell viability in *sh*CTRL cells, *FSTL5* knockdown abolished the effect of Activin A on cell viability (Figure 7D). These findings indicate a functional link between FSTL5 and Activin A, whereby loss of *FSTL5* blunts canonical signaling and dampens Activin A-mediated growth. Consistently, after 1h of Activin A treatment, p-SMAD2 proteins levels increased significantly in control condition, thus indicating pathway activation. In *FSTL5*-silenced cells, however, this induction was attenuated, leaving p-SMAD2 levels below those of stimulated control cells which may explain the defect in cell growth. Extending the readout to downstream transcription factors, 24h of Activin A treatment increased CRX and NRL in shCTRL cells (Figure 7E). In *FSTL5*-deficient cells, Activin did not produce a significant change in CRX levels, whereas it partially restored NRL, rising above the sh*FSTL5* baseline but still below Activin-treated controls, supporting a model in which FSTL5 positively tunes NRL and CRX expression via the Activin/SMAD axis (Figure 7E).

**Figure 7.**
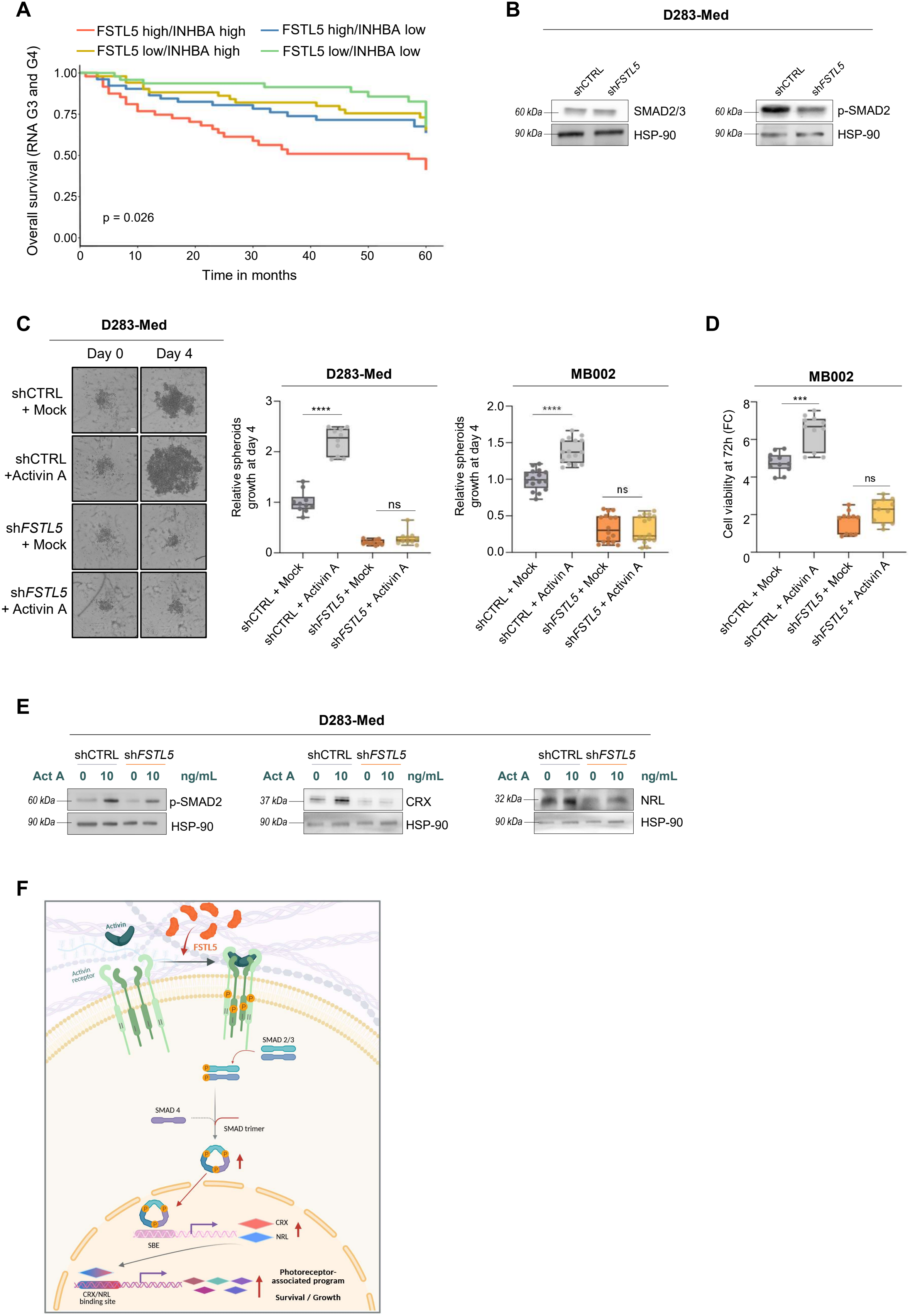
FSTL5 modulates the Activin/SMAD2 pathway to regulate NRL and CRX. (**A**) Kaplan-Meier overall survival for combined G3/G4 medulloblastoma patients, stratified into four groups by *FSTL5* and *INHBA* expression. From the bottom (red line) to the top (green line): FSTL5 high/INHBA high, n=48 (red); FSTL5 high/INHBA low, n=52 (blue); FSTL5 low/INHBA high, n=52 (yellow); FSTL5 low/INHBA low, n=48 (green). Statistical significance was calculated by log-rank test (**B**) Representative western blot analysis of D283-Med cells 72h post lentiviral infection with either shCTRL or sh*FSTL5* showing total SMAD2/3 and p-SMAD2 levels. HSP-90 was used as loading control. (**C**) *Left panel*: Representative IncuCyte images of spheroids from D283-Med cells transduced with shCTRL or *shFSTL5* at Day 0 and Day 4 of Activin A treatment at 10ng/mL (scale bar 100μm). *Right panel*: Boxplot of relative D283-Med and MB002 spheroids growth at Day 4 after mock or Activin A treatment. Cells used for spheroids were previously transduced with shCTRL or sh*FSTL5.* Each spheroid area was measured over 4 days and normalized to the area of the corresponding spheroid at Day 0. D4/D0 ratio was normalized relative to control condition to obtain relative growth. Statistical comparison was performed using two-way ANOVA with Sidak’s multiple comparisons test among shCTRL+Mock *vs* shCTRL+ActivinA, sh*FSTL5*+Mock *vs* sh*FSTL5*+ActivinA: ****p<0.0001; ns: not significant. (**D**) Boxplot showing cell viability measured using CellTiter-GLO 3D assay in MB002 cells transduced with shCTRL or sh*FSTL5* and then treated with mock or Activin A at 10ng/mL for 72h. Cell viability is expressed as fold change (FC) of value at 72h relative to the mean T0 value of the corresponding biological replicate. Individual points represent technical replicates from three independent biological replicates. Statistical comparison was performed using two-way ANOVA with Sidak’s multiple comparisons test among shCTRL+Mock *vs* shCTRL+ActivinA, sh*FSTL5*+Mock *vs* sh*FSTL5*+ActivinA: ***p<0.001; ns: not significant. (**E**) Representative western blot analysis of D283-Med cells 72h after transduction with either shCTRL or sh*FSTL5* followed by Activin A (10ng/mL) treatment. p-SMAD2 levels were analyzed after 1h of Activin A (10ng/mL) treatment, CRX and NRL levels after 24h of treatment. HSP-90 was used as loading control.

Overall, these data indicate that FSTL5 functions upstream of the Activin/SMAD2 cascade, thereby potentiating signaling to promote NRL and CRX expression, which in turn activates a photoreceptor-related program as well as a proliferative cell state. In G3 MB, this positioning provides a mechanistic link between FSTL5 expression and aggressive behavior and suggests that disrupting the FSTL5-Activin axis could attenuate the photoreceptor-associated program and, therefore, MB tumor growth.

## Discussion

In the present study, we investigate the role of the secreted protein Follistatin-like 5 (FSTL5) in medulloblastoma (MB) and retinal models. Our data indicate that FSTL5 is a key driver of G3 MB tumorigenesis, which could be exploitable therapeutically.

We showed that cell-surface proteome profiling of our MB cohort not only recapitulated established subgroup structure but also revealed surface-accessible candidates with translational potential. Notably, B7-H3 (CD276), a promising CAR-T target in pediatric CNS tumors^42^, was detected at the proteome level in all the tumors (see Table S1-4), supporting its therapeutical relevance. Interestingly, EPHA2, currently in clinical trial as a target for CAR-T in pediatric osteosarcoma^43^ and in glioblastoma^44^, was found to be specific of G3 MBs, raising the question of its potential translation as targeted therapy for G3 treatment. In addition, within G3 MB, we identified FSTL5 as highly enriched across the three proteomic subtypes of G3 MB, and to a lesser extent in G4, with high expression associated with aggressive clinical features. This aligns with prior work identifying *FSTL5* as a prognostic marker in G3/G4 medulloblastoma^13^. Whilst neither we nor others have detect a global correlation between *FSTL5* and *MYC*^13^, a hallmark of G3 MB, concomitantly high *FSTL5* and *MYC* expression in our cohort tracks with the poorest outcomes and highest relapse rate consistent with a model in which FSTL5 and MYC may operate in parallel or convergent pro-tumorigenic pathways. Importantly, across G3 MB subtypes, *MYC* amplification is not always a reliable proxy for aggressiveness. For example, G3 subtype III, as defined by Norhcott et al.^6^, shows worse 5-year survival than subtype II despite lower *MYC* amplification rates^6,45^. Similarly, Cavalli subtype G3α exhibits metastatic dissemination comparable to G3γ, even though *MYC* amplification characterizes G3γ alone^7^. These observations, together with elevated relapse rate in *MYC*-high/*FSTL5*-high patients, underscore the prognostic value of FSTL5 in G3 MB and highlight that the co-expression of *FSTL5* and *MYC* marks a subset of G3 MB with particularly aggressive clinical behavior. This pro-tumoral effect of FSTL5 in MB contrasts with findings in hepatocellular carcinoma (HCC), where *FSTL5* overexpression correlates with improved survival and a tumor-suppressive role. In that context, *FSTL5* overexpression enhanced apoptosis and inhibited the Wnt/β-catenin, thereby restraining proliferation^46,47^. Divergent effects are not unexpected, as Follistatin-like proteins participate in multiple signaling networks and can act oppositely depending on context. For example, *FSTL3* expression correlates with favorable prognosis in hepatocarcinoma and breast cancer, but with poor outcomes in renal cell carcinoma, where it promotes epithelial-mesenchymal transition^48,49^.

An aberrant photoreceptor-associated program in MB has been recognized since the ‘90s, when some MB tumors were identified positive to S-antigen and rod-opsin, specific antigens of retinal cells, and photopigment responses^50,51^. To date, the role of this aberrant program is not fully understood, however, recent studies show that *NRL* and *CRX*, master regulators of photoreceptor development, are crucial for G3 MB persistence and maintenance^11^. It has been recently found that MB share a common tumor-associated photoreceptor signature (TAPS) with pineoblastoma and retinoblastoma^52^. These two latter tumors originate from light-sensitive cells that then normally express photoreceptor-associated genes. However, as for MB, the origin of this program remains unknown. Gudenas et al. suggest that the unipolar brush cell developmental lineage suspected to be at the origin of G3-G4 MB^3,4^ express some photoreceptor-associated genes^52^. Nevertheless, this expression seems very low compared to the cell-of-origin of pineoblastoma and retinoblastoma and may then not fully explain the source of TAPS in MB cells. FSTL5 being physiologically expressed in the unipolar brush cell lineage at low level during cerebellum development^53^ (see https://apps.kaessmannlab.org/sc-cerebellum-transcriptome/) we can speculate that an increase in FSTL5 expression during the transformation of G3-G4 MB cell-of-origin may stabilize and further promote TAPS through a SMAD-dependent mechanism. The cause of higher expression of FSTL5 in G3-G4 MBs is unknown as FSTL5 locus has never been reported to present copy number alteration in MB. However, analysis of differentially regulated enhancers and super-enhancers in MB subgroups showed that FSTL5 may be a target of super-enhancers in G3 MB^54^. In addition, mutations of epigenetic regulators are frequent in G3-G4 MBs^55^ and it may also account for the elevated expression of FSTL5. In line with this hypothesis, analysis of recently published methylation data of MB reveals that several differentially methylated regions in G3 and G4 MB actually lay in FSTL5 locus^56^.

The correlation between FSTL5 and retinal biology is also consistent with its physiological expression. While direct causal evidence has not been reported, human single-cell RNA sequencing detects *FSTL5* in retinal tissues, within rods and cones photoreceptors, alongside *NRL* and *CRX*, and in bipolar cells. In human retinal organoids, pseudotime analysis places *FSTL5* before *CRX* and *NRL*, with signal localized to the outer organoid layers corresponding to the photoreceptor region (data available at https://eyesee4is.ethz.ch). Our results obtained in zebrafish, where retinal cell-types, gene regulatory programs, and eye morphogenesis, resemble those in humans^57,58^ further support a role for FSTL5 in photoreceptor morphogenesis, likely through organizing or modulating cell-surface/extracellular cues, and the upstream role we infer in G3 MB. This also revealed that high expression of *FSTL5* in MB may activate a developmental program normally restricted to retina. Beyond oncology, our findings may also have implications for eye-related diseases and in particular for retinitis pigmentosa (RP), a group of inherited retinal dystrophies marked by progressive rod-cone degeneration^59,60^. Indeed, several unresolved RP pedigrees map to chromosome 4q32-q34 (RP29) with no causal gene identified^61^. Given that *FSTL5* lies at 4q32.2 and our data point to a role in photoreceptor development/maturation, *FSTL5* merits consideration as a candidate gene for RP29, pending targeted genetic and functional validation.

Our observations also raised the question of how FSTL5 exerts upstream control on photoreceptor-associated genes. FSTL5 belongs to the Follistatin-like protein (FSTL) family, key modulators of the TGF-β superfamily signaling pathway, including Activins and BMPs^14^. As a matter of fact, FSTL1 binds BMPs ligands with high affinity and is essential for uterine development^62^, while FSTL3 neutralizes Activin. Of note, FSTL3 deficiency leads to dysregulated Activin B activity and impaired pancreatic islet development and function^63^. Beyond FSTL family members, amplification of type II Activin receptors, along with type I receptor TGF-β receptors, is frequently found in G3. In G3α, which shows high *INHBB* (gene for Activin B), autocrine Activin B signaling sustains MB tumorigenesis^39^, consistent with our observation of increased cell proliferation in G3 MB cell lines. Activin A, in contrast, is critical for transcriptional activation of *NRL* and *CRX* in the retina biology^38,64^. Accordingly, our results suggest an Activin-dependent regulation of NRL and CRX in MB which is promoted by FSTL5. However, the molecular basis of FSTL5/Activin regulation remains unresolved. Follistatin and Follistatin-like proteins are mainly described as antagonists of TGF-β superfamily ligands. However, FSTL1 has been described as an agonist of TGF-β in chondrocytes and mesenchymal stem cells^65,66^, in line with the agonistic effect of FSTL5 on Activin. In addition, unlike other Follistatin-like proteins, FSTL5 lacks canonical Follistatin domains (FSDs) and instead contains Kazal-type domain, proposed to bind Activin^67,68^. FSTL5 may therefore interact weakly or differently with Activin ligands, or indirectly bias signaling by affecting BMP activity. FSTL5 also harbors Ig-like and EF-hand-like modules that could mediate contacts with extracellular-matrix components or receptors, positioning it as an extracellular scaffold that enhances Activin-receptor proximity. Given that BMP ligands can engage Activin type II receptors (ActRIIA/ActRIIB)^69,70^ and that crosstalk between Activin and BMP pathways is well documented^71^, an alternative hypothesis is that FSTL5 modulates BMP signaling upstream, influencing ligand capture at ActRIIA/B and subsequent pairing with type I receptors (ALK-2/3/6 vs. ALK-4/7). However, at present these models remain speculative and require structural and biochemical validation.

Together, our findings identify FSTL5 as an extracellular regulator connecting Activin/SMAD signaling to an NRL/CRX-centered photoreceptor program in G3 medulloblastoma. The role played by FSTL5 during retinal development supports a model in which malignant cells co-opt a physiological developmental program to sustain tumor growth. More broadly, these findings illustrate how extracellular signaling can maintain aberrant lineage states in cancer and identify FSTL5 as a potential vulnerability of high-risk medulloblastoma.

## Supporting information

Spupplementary Table 1

Spupplementary Table 2

## Acknowledgments

We thank all members of the animal facilities. This work was supported by grants from GEFLUC Les Entreprises contre le Cancer Paris-Ile-de-France (to B.B), Fondation ARC pour la Recherche sur le Cancer (PJA2022050004992 to B.B), Ligue Nationale Contre le Cancer (labellisation to O.A.) and Université Paris Saclay (fonds MESRI to C.C). This study was also supported by the Center Paris Kids Cancer (INCa-Cancer_18696) and the VAGABOND project, which received funding from the European Union Horizon 2020 Research and Innovation Program (H2020-MSCA-ITN-2020) under grant agreement 956285 (to V.L.R.)

## Author Contributions

Conceptualization, P.A, J.T, O.A and B.B; Methodology, V.L.R, J.T, D.C, A.B and B.B; Software, T.L, J.T and B.B; Validation, V.L.R, C.C, V.M; D.C, A.B, C.L, J.T and B.B; Formal analysis, V.L.R, C.C, T.L, J.T and B.B; Investigation, V.L.R, C.C, V.M, H.Y, J.T, L;F, I.B, G.C, D.C, A.B, C.L, and B.B; Resources, P.V, K.B, and C.D; Data Curation T.L, J.T; Writing V.L.R, J.T, I.B, J.S, O.A and B.B; Visualization V.L.R, T.L, J.T and B.B; Supervision, P.A, O.A and B.B; Project administration, O.A and B.B; Funding acquisition, O.A and B.B

## Material and Methods

### Data and code availability

Bulk and SnRNAseq data raw data generated in this study have been deposited in GEO and are publicly available as the date of publication. Accesion numbers are provided in the Key Ressources Table…..

### Mice Husbandry

Athymic Nude (nu/nu) mice were purchased by Janvier Labs (Le Genest-Saint-Isle, France). Animal care and use for this study were performed in accordance with the recommendations of the European Community (2010/63/UE) for the care and use of laboratory animals. Experimental procedures were specifically approved by the ethics committee of the Institute Curie CEEA-IC #118 (Authorization #55751-2025050514181439 v2 given by National Authority) in compliance with the international guidelines.

### Zebrafish Housing and Husbandry

Adult zebrafish were housed at a density of five individuals per liter in controlled aquatic conditions, in compliance with European standards for zebrafish maintenance and welfare. The following environmental parameters were maintained: a 14:10 h light-dark photoperiod, water temperature at 26.5 ± 1 °C, pH maintained at 7.8 ± 0.1, conductivity at 240 ± 30 μS/cm, with NH₄⁺ and NO₂⁻ levels below detection limits and NO₃⁻ concentrations kept under 50 mg/L.

Fertilized embryos were maintained at 28 °C and cultured until 5 days post-fertilization (dpf). For the initial two-week feeding period, larvae received live rotifers (Brachionus plicatilis) at a rate exceeding 500 individuals per fish daily, after which they were transitioned to commercial dry feed (Skretting, Gemma Micro) administered twice daily until apparent satiation.

The experimental work utilized the AB zebrafish strain sourced from the European Zebrafish Resource Center (Germany). All experimental protocols adhered to European Union Directive 2011/63/EU requirements and received approval from the institutional ethics committee (authorization no. 59 CEEA).

### Cell culture

HEK293T cells, purchased by the American Type Culture Condition (ATCC), were cultured in Dulbecco’s Modified Eagle Medium (DMEM, GIBCO) supplemented with 10% fetal bovine serum (FBS, Sigma), 1% L-glutamine (GIBCO) and 1% Penicillin-Streptomycin (Pen-Strep, Sigma-Aldrich). D283-Med cells were maintained in Minimum essential Medium (MEM, GIBCO) supplemented with 10% FBS, 1% Pen-Strep, 1% MEM non-essential amino acids solution (MEM NEAA, GIBCO), and 1% Sodium Pyruvate (GIBCO). MB002 cells were cultured in a 1:1 mixture of Neurobasal medium (GIBCO) and DMEM: Nutrient Mixture F12 (DMEM/F12, GIBCO) supplemented with 1% L-glutamine, 1% Pen-Strep, 1X serum free supplemented B27 minus vitamin A (GIBCO), 1% MEM NEAA, 1% Sodium Pyruvate, 7.5% Sodium bicarbonate (GIBCO), 25mM Hepes buffer (GIBCO), 10 ng/mL recombinant human Epidermal Growth factor (EGF, Tebu), 10 ng/mL recombinant human Fibroblast Growth Factor (FGF, Tebu), 4 μg/mL Heparin, Leukemia inhibitory factor (LIF, Stemcell Technologies).

For *in vitro* culture of PDXs, tumors were enzymatically dissociated in Neurobasal medium containing 1 mg/mL DNase I (Sigma-Aldrich), 2.5 mg/mL Collagenase P, and 2.5 mg/mL Collagenase/Dispase (Roche, Basel, Switzerland), supplemented with B27 minus vitamin A and N-2 supplement (Invitrogen, Waltham, MA, USA). The resulting cell suspension was then enriched using a two-phase Percoll (Sigma) density gradient. The purified tumor was pre-plated for 1h at 37°C with 5% of CO2 and maintained in culture using Tumor Cell Medium (TCM). TCM consists of Neurobasal medium supplemented with 2% B27 minus vitamin A, N-2 supplement, 1% Pen-Strep, BSA, EGF, FGF.

For lentiviral infections and functional assays, D283-Med and MB002 cells were grown under adherent condition on dishes or multi-well plates pre-coated with poly-D-lysine (Millipore). To detach adherent cells, cultures were washed twice with PBS and incubate for 5 minutes at 37°C with 0.05% Trypsin (GIBCO), and trypsinization was quenched with twice the volume of complete medium. Cells were collected by centrifugation (700x g, 5 min) and resuspended in appropriate medium. PDXs were instead infected in suspension, centrifugated and washed twice with PBS. For functional assays were maintained in suspension in 96-multiwell plates round bottom.

Spheroids from D283-Med cell and PDXs (PDX7, and PDX3) were generated following the protocol of Roper & Coyle, 2002 (Roper and Coyle 2022) and maintained in DMEM/F-12 supplemented with 2% B-27, 1% N-2 supplement, 2 µg/mL Heparin, 20 ng/mL EGF, and 10 ng/mL FGF.

Mycoplasma contamination in cell cultures was routinely detected using a PCR detection kit (Applied Biological Materials, Richmond, BC, Canada).

### Plasmids

For *in vitro* and *in vivo* experiments lentiviral shRNA constructs targeting human *FSTL5* (shFSTL5, target sequence: 5′-GGAGATAAGTGCAAGACTACT-3′) and a non-targeting control (shCTRL) were designed and purchased from VectorBuilder in the pLV backbone. The shFSTL5 vector expressed GFP, while the control vector was non-fluorescent. The *FSTL5* overexpression construct (pcDNA3.1(+)-FSTL5-C-(K)-DYK) and the corresponding control vector were also obtained from VectorBuilder in the pLV backbone. For lentiviral packaging, the second-generation helper plasmids psPAX2 (Addgene #12260) and pMD2.G (VSV-G envelope, Addgene #12259) were used. All plasmid sequences were verified by Sanger sequencing before use.

### Antibodies

The following antibodies were used in this study: rabbit anti-FSTL5 (PA5-95795, Invitrogen, 1:1000 for WB), rabbit anti-Cleaved-PARP1 (ab32064, Abcam, 1:1000 for WB), rabbit anti-NRL (PA5-37003, Invitrogen, 1:500 for WB), rabbit anti-CRX (PA5-32182, Invitrogen, 1:1000 for WB), rabbit anti-BCL-XL (54H6, Cell Signaling Technology, 1:1000 for WB), rabbit anti-phospho-SMAD2 (3108S, Cell Signaling Technology, 1:1000 for WB), mouse anti-β-Actin (C4) (sc-47778, SCBT, 1:1000 for WB), mouse anti-GAPDH (#5174, CST, 1:1000 for WB), mouse anti-Vimentin (ref, 1:1000 for WB), rabbit anti-HSP-90 (ab203126, Abcam, 1:1000 for WB), rabbit anti-SMAD2/3 (8685, Cell Signaling Technology, 1:1000 for WB). HRP-conjugated secondary antibodies (1:10,000) were purchased by Bethyl Laboratories (Waltham, MA, USA).

### Treatments

For *in vitro* treatments, culture dishes were not pre-coated. At 72h after lentiviral infection, cells were seeded in 6-well plates and treated with recombinant Activin A (Bio-Techne) or Activin B (Bio-Techne) for 1h or 24h. For co-treatment experiments, the inhibitor SB431542 (STEMCELL Technologies) was added 24h before Activin A treatment and maintained during stimulation. Activin A and B were reconstituted at 100μg/mL in 4mM HCl and used at the final concentrations of 10ng/mL, and 25ng/mL. SB431542 was prepared at the concentration of 10mM in DMSO and used at the final concentration of 25μM. D283-Med-derived spheroids were seeded at 500 cells per well in 96-well plates. After 24h, spheroids were treated with recombinant Activin A, Activin B or with SB431542 for 4 days.

### Western blotting (WB)

Cells pellets were lysed with RIPA buffer supplemented with Complete protease inhibitor cocktail (Roche) and phosphatase inhibitors (Roche). Lysates were clarified by centrifugation at 21,000xg for 30 min at 4°C and protein concentration in the supernatant was determined using the Pierce BCA protein assay kit (ThermoFisher). Proteins were therefore desaturated by boiling in SDS loading buffer for 5 min at 95°C and separated by SDS-PAGE. Proteins were transferred to an ethanol-activated nitrocellulose membranes (Millipore) using a wet transfer system in Tris-glycine buffer containing 20% methanol. Membranes were blocked for 1h a RT in either 5% non-fat dry milk in Tris-buffered saline containing 0.1% Tween 20 (TBS-T), or 5% BSA in TBS-T, followed by incubation with the indicated primary antibodies overnight at 4°C. After washes in TBS-T, membranes were incubated with HRP-conjugated secondary antibody for 1h at RT. Signals were developed with Immobilon Forte HRP substrate (WBLUF0500, Millipore) and imaged on Vilber chemiluminescence system.

For protein analysis from culture supernatants, media were collected and cleared at 1,600 rpm for 5 min to remove debris. Proteins were precipitated by adding in 1% (w/v) sodium deoxycholate and incubating 30 min on ice, followed by addition of 7.5% (v/v) trichloroacetic acid (TCA) and incubation for 60 min on ice. Precipitated proteins were pelleted at 15,000 × g for 5 min at 4 °C, and the supernatants were discarded. Pellets were washed twice with 1 mL ice-cold acetone (–20 °C), with 5 min incubation at –20 °C after each wash. Pellets were air-dried and resuspended in 40 μL of 10 mM Tris–HCl (pH 6.8) containing 1% SDS. Samples were therefore desaturated by boiling in loading buffer for 5min at 95°C and processed for SDS-PAGE and immunoblotting as above.

### mRNA expression analysis, quantitative real time PCR (RT-qPCR)

Total RNA was extracted using the RNaeasy Mini Kit (QIAGEN) as per manufacter’s protocol. cDNA synthesis was performed using SuperScript^TM^ III First-Strand Synthesis SuperMix for RT-qPCR (11752050, Invitrogen) according to the manufacturer’s protocol. 1μg of the RNA extracted was subjected to quantitative real-time PCR (RT-qPCR) using SYBR Green Universal Master Mix (4309155, Applied Biosystem) and QuantStudio 5 machine (Applied Biosystem). The average threshold cycles (Ct) of three technical replicates per sample were used to quantify transcript levels in each sample amplified. Data were therefore normalized to the endogenous housekeeping genes and expressed as fold change (FC) relative to the control sample value. Primer sequences are listed in (**Table 1**).

**Table 1.**
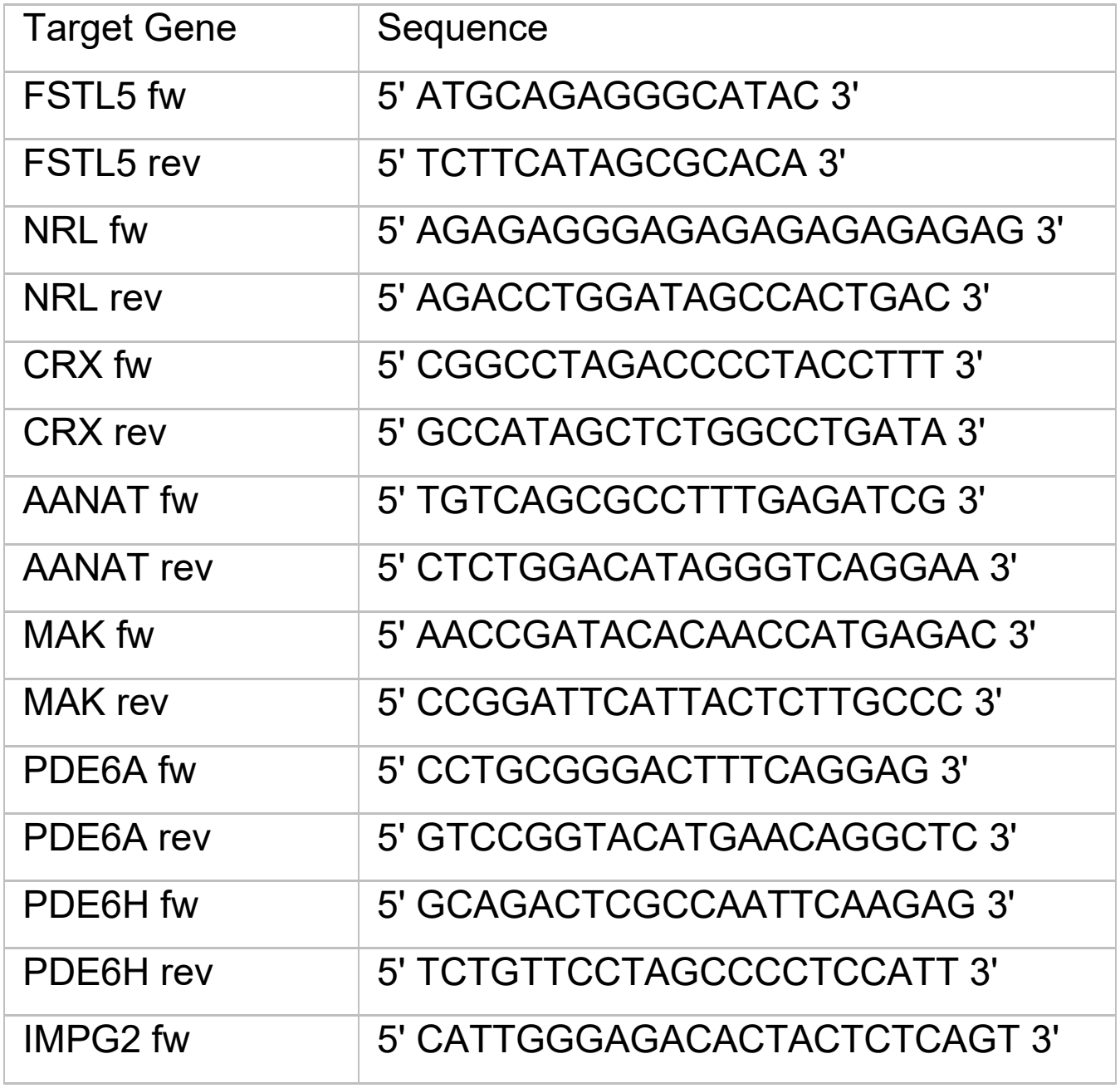
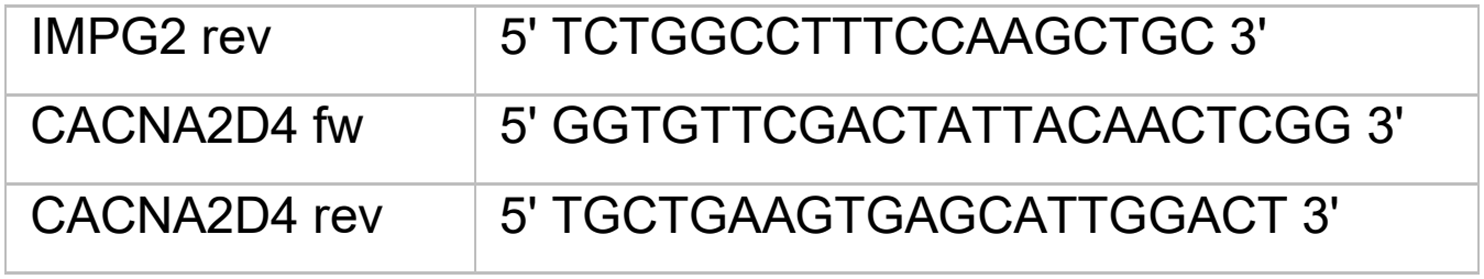
Primer sequence for RT-qPCR. Fw: forward; Rev: reverse.

### Lentiviral production and infection

HEK293T cells were seeded on 75-cm^2^ culture flasks (353136, Corning) at 4x10^6^ cells per flask one day before transfection. For lentiviral production, 3,9 μg of lentiviral vector, 1 μg of psPAX2, 1 μg of pMD2-VSVG, and 19 μl of X-tremeGENE^™^9 DNA Transfection Reagent (XTG9-RO, Roche) were mixed in 600 μl of Opti-MEM (Gibco). The mixture was then incubated at room temperature for 20 minutes before added to cells. After 24 hours, the medium was replaced with 10 ml of optimal culture medium for the target cells. Viral supernatant (10 mL) was collected 24 hours after and the collection was repeated twice at 24h intervals. For infections, target cells were seeded at 40% confluency in 6-well plates (Corning) or 96-cells plating (Corning) and infected with purified lentiviral particles for 72 hours.

### Cell proliferation assay

Cell proliferation *in vitro* was monitored using the IncuCyte Live-Cell Analysis System (Sartorius). For monolayer cultures, D283-Med cells were seeded in 96-well plates (Cat#353072, Corning) precoated as described above, at 10,000 cells/well in 200μL of culture medium. For rescue experiments, cells were first transduced with an FSTL5-overexpressing or control vector for 48h, followed by infection with lentiviral particles encoding either short-hairpin RNAs targeting FSTL5 or a non-targeting control (shCTRL) for 72h. Wells were scanned every 3 h for 3–4 days starting 72 h after the second infection. Images were analyzed using IncuCyte software to quantify cell confluence, expressed as fold change (FC) ± SD relative to time 0 (T0) of n=3 experiments.

For spheroid growth assays, cells were seeded in ultra-low attachment round-bottom 96-well plates (ref 7007, Corning Costar®) at 1,000 cells per well in 200μL of medium. Spheroids were imaged every 24-48h for up to 10 days starting 4 days after infection, and for 4 days when monitoring treatment effect. Spheroid diameters were measured using IncuCyte software, and average values were normalized to T0 (n=3 experiments).

### CellTiter-GLO assay

D283-Med cells were seeded in precoated 96-well plates, at the density of 10,000 cells per well in 100 µL of medium. MB002 cells were seeded at the same density, while PDX7 cells were plated at the density of 150,000 cells per well. 72h post-infection with shRNAs, each condition was plated in triplicate wells for each time point over a 4-day period. Cell viability was assessed using the CellTiter-Glo assay (Promega) for D283-Med and CellTiter-Glo 3D (Promega) for MB002 and PDX7, according to the manufacturer’s guidelines, starting from 24h after plating. 10 or 30 minutes after reagent incubation at room temperature, cells were lysed by adding an equal volume of the prepared reagent directly to the wells. 100 µL of lysate was transferred to an opaque white flat-bottom 96-well plate (Cat#3355, Corning) for luminescence measurement using a Tristar 3 Multimode Reader (Berthold Technologies). Raw luminescence values were background-subtracted and the mean luminescence of technical replicates for each condition and time point was calculated, and values were normalized to the mean luminescence of shCTRL at T0. Data were expressed as fold change ± SD and analyzed using GraphPad Prism software (v9.1.2).

### Cell-cycle assay for flow cytometry

D283-Med and MB002 cells were harvested 3 days after infection with lentiviral shRNAs and seeded on pre-coated 6-well plates at 1,5x10^6^ cells per well. Cell-cycle analysis was performed 24h later, corresponding to 4 days post-infection. EdU incorporation was assessed using the Click-IT^TM^ Plus EdU Alexa Fluor^TM^ 647 Flow Cytometry assay Kit, following the manufacturer’s instructions. Briefly, EdU (10μM) was added to the culture medium prior to harvesting for 1h. Cells were then fixed and permeabilized and incubated 30 min at RT with FxCycle^TM^ Violet Ready Flow^TM^ reagent to stain DNA content. Samples were acquired by flow cytometry, and data were analyzed using FlowJo software using bivariate plots of EdU incorporation *vs* DNA content to determine the fraction of cells in G0/G1, S, and G2/M phases. Histograms and statistical analyses were generated using GraphPad Prism software (v10.6.1).

### Animal studies

For orthotopic xenografts, D283-Med cells were coated as described above, and PDX cells were purified as previously described. Subsequently, cell lines and PDXs were co-transduced for 72h with lentiviral vectors expressing either sh*FSTL5* or shCTRL. Cells were resuspended on ice at 1 × 10⁵ cells for D283-Med and 1 × 10⁶ cells for PDXs in 7 µL of a 1:1 mixture of Matrigel (Corning) and calcium/magnesium-free PBS (CMF-PBS). Prior to injection, immunocompromised nu/nu mice were anesthetized with 2% isoflurane and positioned in a stereotactic frame. A small incision was made, and a burr hole was drilled over the cerebellum following the coordinates from the Franklin and Paxinos mouse brain atlas. The 7 µL cell suspension was slowly injected into the cerebellum using a Hamilton syringe mounted on a micromanipulator at a controlled rate of 2 µL/min with a microinjector (LEGATO130, KdScientific). Post-injection, animals were monitored daily for neurological signs. When symptoms developed, tumor masses were surgically excised for subsequent analyses.

### RNA extraction and sequencing

D283-Med cells either overexpressing or silenced for FSTL5, as well as D283-Med cells obtained from FSTL5-overexpressing tumors grown in nude mice, were collected for RNA sequencing. Total RNA was extracted using the RNeasy Plus Mini Kit (Qiagen) following the manufacturer’s protocol. RNA integrity and concentration were evaluated with the RNA 6000 Nano assay on an Agilent Bioanalyzer. 1μg of the total RNA from each sample was used to prepare barcoded libraries with the TruSeq Stranded RNA LT Kit (low-throughput protocol; Illumina, San Diego, CA, USA). Sequencing was carried out on the Illumina NovaSeq platform with paired-end 100 bp reads (NovaSeq S1, PE100). Raw BCL output files were converted and demultiplexed to generate FASTQ files for downstream analysis.

### RNA-sequencing data processing

RNAseq raw data were processed using an in-house pipeline developed at the Institut Curie Bioinformatics Core Facility, following standard analysis protocols in the field and available at https://github.com/bioinfo-pf-curie/RNA-seq (https://doi.org/10.5281/zenodo.7837455). Briefly, raw sequencing reads were first checked for quality with Fastqc and trimmed for adapter sequences with the trimGalore software. Trimmed reads were then aligned on the human hg38 genome using STAR version 2.7.36 aligner ^72^ and finally generated a raw count table for each gene based on GENCODE v34 annotation. The downstream analysis was then restricted to protein-coding genes and all genes having no count across all samples were filtered out before normalization. Raw counts were normalized using the vst (Variance Stabilizing Transformation) method from Bioconductor DESeq2 package^73^.

Differential expression in FSTL5-depleted D283-Med cell lines versus shCTRL was obtained with Deseq2 package. Genes with log_2_(FoldChange) <-1 and Adjusted P-value < 0.05 were tested for functional enrichment in Gene Ontology Biological Process using gProfiler (https://biit.cs.ut.ee/gprofiler/gost)^74^, ShinyGO (https://bioinformatics.sdstate.edu/go/)^75^ and Panther classification system (https://pantherdb.org/)^76^ and terms found enriched with the three tools were selected.

### Transcription Factor activity inference (DecoupleR)

Transcription Factor (TF) activities were inferred using DecoupleR tool^77^ using bulk RNAseq data and the Univariate Linear model (ULM) as statistical method. TF activities were computed using Stat score from DESeq2 differential analysis as input and TF-target gene interaction networks from CollecTRI database^78^.

### Tumor dissociation and single nucleus RNA-sequencing (snRNA-seq)

snRNA-seq was performed on two different G3p_c tumors. Nuclei were isolated from frozen patient tumor samples using an optimized Miltenyi Biotec protocol. Briefly, nuclei suspension were prepared by combining mechanical tissue dissociation and cell lysis using the gentleMACS™ Octo Dissociator. The resulting suspension will be then filtered to remove aggregates and tissue debris, and nuclei will be purified by magnetic separation using microbeads and columns (Miltenyi Biotec). The final pellet was resuspended in TCM. Cell concentration and viability were assessed by trypan blue and single-cell suspension were loaded onto the 10x Genomics cassette targeting 20000 cells per sample, following the manufacturer’s recommendation. GEM generation, reverse transcription, cDNA amplification, and 3’ gene-expression library construction were performed according to the 10x Genomics standard protocols. For cDNA yields were quantified with Qbit 1X dsDNA HS assay (ThermoFisher) and quality-checked on an Agilent Bioanalyzer with the High sensitivity DNA kit. Libraries were sequenced on an Illumina NoveSeq X using the 1.5B 100 cycle kit.

### snRNA-seq data pre-processing and analysis

Raw sequencing data (FASTQ files) generated on the Illumina NovaSeq X platform were processed using Cell Ranger (v8.0.1), including demultiplexing, alignment to the GRCh38 human reference genome, gene counting, and aggregation. Subsequent post-processing steps, including filtering, normalization, feature selection, dimensionality reduction, and clustering, were performed with Seurat version 5^79^, together with additional R packages for specific quality-control steps and batch-effect correction. Quality control was performed separately for each sample. Low-quality nuclei were identified using the median absolute deviation (MAD) metric, implemented in the scuttle package^80^. Nuclei with low library size or number of detected genes, or high mitochondrial or ribosomal RNA content, were excluded using a threshold of 3 MADs from the median. Ambient RNA contamination was then estimated using the decontX() tool^81^, and nuclei with contamination scores above the 95th percentile of the sample-specific distribution were discarded. Finally, doublets were identified using the scDblFinder() function from the scDblFinder package^82^. Nuclei classified as doublets were removed, and only singlets were retained for further analyses. Remaining nuclei were normalized and variance-stabilized using the SCTransform() function^83^, with 3,000 variable features selected and negative binomial regression performed using the glmGamPoi method^84^. In parallel, the counts were log-normalized using the NormalizeData() function, with a global scaling factor of 10,000 for expression-based visualizations. Principal component analysis (PCA) was conducted on the SCTransform-normalized data using the selected variable features, retaining 50 principal components. The first 25 PCs were used to construct a shared nearest-neighbor (SNN) graph using the FindNeighbors() function^79^ with *k* = 20, followed by Louvain clustering with the FindClusters()^79^ function at a resolution of 0.3. UMAP was used to visualize the resulting clusters in two dimensions, with the RunUMAP() function^85^.

To account for inter-sample batch effects, Harmony correction was applied to the first 25 PCs using sample identity as the grouping variable and θ = 4, with the RunHarmony() function from the Harmony package^86^. A new SNN graph was constructed from the 25 Harmony-corrected embeddings using *k* = 20, followed by Louvain clustering at a resolution of 0.25 and UMAP visualization. Tumor cell populations were annotated according to the transcriptional axes and cell states described by Joshi et al.^25^. The 108 transcription factor–gene regulatory networks (TF-GRNs) associated with these axes and cell states were used to annotate the clusters based on signature scores calculated for each nucleus with the AddModuleScore() function from the Seurat package. The “ribosomal active” cluster was annotated after gprofiler analysis of the top 35 differentially expressed genes identified using wilcoxauc() function from presto package. Tumor microenvironment (TME) cell populations were annotated based on the expression of canonical cell-type-specific marker genes.Feature plots were performed using the FeaturePlot_scCustom() function from the scCustomize package^87^. Cell-cycle phase assignment was performed using the CellCycleScoring() function based on canonical S- and G2/M-phase gene signatures^86^. Transcription Factor (TF) activities were inferred using DecoupleR tool^77^. Activin pathway components score was computed for each cell using the AddModuleScore_UCell() function from the UCell package^88^ and density of the score was plotted using the plot_density() function from the Nebulosa package^89^.

### Analysis of MB-COMICS cohort RNA-seq data (341 Primary tumors)

RNAseq expression analysis was performed on a cohort of 341 primary medulloblastoma, collected by Ayrault Lab, as previously described in detail^12^. Briefly, RNAseq raw data were firstly processed using an in-house pipeline developed at the Institut Curie Bioinformatics Core Facility, following standard analysis protocols in the field and available at https://github.com/bioinfo-pf-curie/RNA-seq. Then raw counts were normalized using the vst (Variance Stabilizing Transformation) method from Bioconductor DESeq2 package^73^. RNAseq raw dataset is available in EGA repository under the accession number EGAD50000000600. Survival analysis and Kaplan Meyer curves were generated using R packages survival and survminer and pvalue was computed using log-rank test. Barplots, boxplots and Pearson correlation analysis were generated using R packages ggplot2 and ggpubr, respectively.

### Analysis of MB-COMICS cohort Proteomics data (343 Primary tumors)

Proteome expression analysis was performed as previously described^12^. Briefly, the mass spectrometer was operated in data-independent analysis (DIA) mode for peptide acquisition. Raw data files were analyzed using Spectronaut v17 with the spectral library build inhouse and further processed and normalized using myProMS v3.10 (https://github.com/bioinfo-pf-curie/myproms)^90^. Proteome raw dataset is available in PRIDE repository under the accession number PXD053458

Unsupervised Consensus Clustering restricted to surface proteins was performed using ConsensusClusterPlus R libraries^21,22^. For each data set we varied k, the number of clusters, from 2 to 15 and ran the algorithm with 1,000 subsamples for hierarchical clustering method and two Pearson distance metrics. Different scores (RCSI, PAC and relative change in area under CDF curve) have been computed indicating that k=4 (MB subgroups) and K=7 (MB subtypes) are the most stable consistent cluster structure. For the visualization of the consensus matrix and clustering, we have used ComplexHeatmap^91^ and UMAP^92^ R packages. Boxplots were generated using the R package ggplot2 and ggpubr, respectively.

### Generation of fstl5 CRISPR Mutant Zebrafish

A single guide RNA (gRNA) targeting the first exon of the *fstl5* gene was designed using CRISPOR (http://crispor.tefor.net/) against the *Danio rerio* UCSC May 2017 (GRCz11/danRer11) reference genome. The gRNA was optimized for SpCas9, SpCas9-HF1, and eSpCas9 1.1 enzymes using the 20bp-NGG PAM sequence. Selection criteria included proximity to the target locus, high specificity score, minimal predicted off-target effects, and absence of sequence motifs that could compromise cleavage efficiency.

The gRNA was assembled by annealing 100 μM crRNA (sequence: TAAAGAAGGATTCACCCCGC, TTGTGACGGAAGCGGACGAG) with 100 μM tracrRNA (Integrated DNA Technologies, IDT). The annealing protocol consisted of heating at 95°C for 5 minutes followed by gradual cooling to room temperature (20°C). The annealed gRNA was diluted in IDT duplex buffer to a working concentration of 20 μM. RNP complexes were formed using wild-type SpCas9 protein (kindly provided by Jean-Paul Concordet, TACGene, MNHN) combined with the individual gRNAs at final concentrations of 10 μM and 13.3 μM, respectively. Individual RNP complexes were then pooled to reach a concentration of 6,665 µM for each gRNA. RNP complexes were microinjected into one-cell stage zebrafish embryos to assess *in vivo* cleavage efficiency.

To evaluate mutagenesis efficiency, three pools of 10 larvae each were collected at 5 days post-fertilization (dpf) following gRNA injection. Genomic DNA was extracted, and the target region was amplified by PCR and sequenced using Sanger sequencing (Eurofins Genomics). Sequence traces were analyzed using the ICE online analysis tool (Synthego, https://ice.editco.bio/#/) to determine mean cleavage efficiency and frameshift induction frequency.

DNA extraction was performed on pools of 10 larvae or individual fin clips using DNA extraction: Kit DNA Rapid Lyse -Macherey-Nagel. The resulting supernatant was used directly for PCR amplification. Target-specific primers (Forward: GTGTTGCAGGAGTGTAATGTGC; Reverse: CATCATTACACCATAAACTGGAGC) were designed to amplify a 270 bp fragment at 60°C spanning the CRISPR target sites (primers synthesized by Eurogentec). PCR products were sequenced by Eurofins Genomics and analyzed using the ICE Synthego analysis platform to identify and characterize induced mutations.

### FSTL5 Mutant line establishment

A F1 founder fish carrying a 15 bp deletion + 2 bp insertion (TT) was selected, raised to sexual maturity, and outcrossed with wild-type fish to evaluate germline transmission efficiency. F2 offspring were screened for inherited mutations via PCR-based genotyping, followed by confirmation through Sanger sequencing. Stable homozygous knockout lines were established by intercrossing verified heterozygous F3 individuals derived from selected F2 carriers.

### Zebrafish larvae labelling

Zebrafish larvae at 5 days post-fertilization (dpf) were fixed for 24 hours at 4 °C in 4% paraformaldehyde (PFA). After fixation, samples were rinsed in PBST (1× PBS, 0.1% Tween-20) and incubated in a depigmentation solution (30% H₂O₂, 0.05% sodium azide, 0.1% Triton X-100 in 1× PBS) for 90 minutes at room temperature (RT). Following thorough washes, samples were incubated for 24 hours at RT in a permeabilization/blocking solution containing 10% normal goat serum (NGS), 10% DMSO, 100 mM glycine, 0.5% Triton X-100, in 1× PBS. Samples were then incubated for 2 days at RT in a solution (10% NGS, 10% DMSO, 0.2% Triton X-100, 0.05% sodium azide, in 1× PBS) containing YOYO-1 iodide (0.05 µM) and DiIC₁₈ (1 µM).

### Clearing, Mounting, and Imaging

Following labelling, samples were extensively washed in PBST and cleared using the MD⁺ solution (50% sucrose, 20% nicotinamide, 10% triethanolamine, 0.1% Triton X-100; refractive index = 1.47) as described previously^93^. Cleared samples were positioned and oriented in 5 dpf larvae-shaped wells created with a custom PLA mold using 1.5% agarose in MD⁺. They were then covered with a thin overlay of 1.5% agarose in MD⁺ and immersed in MD⁺ for imaging. Image acquisition was performed using an upright Nikon A1R HD laser-scanning confocal microscope equipped with a Piezo Z-objective (2000 µm range), a CFI Plan Apo 10× Glyc immersion objective (working distance = 5.5 mm), and 488 nm and 561 nm diode lasers.

### Chromatin immunoprecipitation and qPCR (ChIP-qPCR)

ChIP was performed on 5x10^6^ D283-Med cells per condition, either untreated or treated with Activin A (10ng/mL for 1h). Cells were crosslinked in PBS containing 1% formaldehyde for 10 min at room temperature, quenched with 0.125 M for 5 min, and washed twice in PBS. For chromatin preparation, pellets were lysed in Cell Lysis Buffer (5 mM HEPES pH 8.0; 85mM KCL; 0.5% NP-40 and protease inhibitors) for 10 min on ice, nuclei were pelleted and resuspended in Nuclei Lysis Buffer (50 mM Tris-HCL pH 8.1; 10 mM EDTA, pH 8; 1% SDS and protease inhibitors). Chromatin was sheared using a Bioruptor Pico (Diagenode) for 8 min (30s on/30s off, high setting) to obtain fragments of ∼200–500 bp. A fraction of sheared chromatin was saved as input control, and the remainder diluted in IP Dilution Buffer (0.01% SDS; 1.1% Triton X-100; 1.2 mM EDTA, pH 8; 16.7 mM Tris-HCl, pH 8.1; 167 mM NaCl). Beads Protein G (Cell Signaling Technology CST9006) were blocked in 0.5% BSA/PBS, incubated with rabbit anti-SMAD2/3 (Cell Signaling Technology CST5678, 10 μl for 10μg DNA) for 4h at 4 °C, washed, and resuspended in IP Dilution Buffer (0.01% SDS; 1.1% Triton X-100; 1.2 mM EDTA, pH 8; 16.7 mM Tris-HCl, pH 8.1; 167 mM NaCl). Chromatin was incubated with the antibody-bead complexes overnight at 4 °C with rotation. Beads were sequentially washed with Low Salt (0.1% SDS; 1% Triton X-100; 2 mM EDTA; 20 mM Tris-HCl, pH 8; 150 mM NaCl) High Salt (0.1% SDS; 1% Triton X-100; 2 mM EDTA; 20 mM Tris-HCl, pH 8; 500 mM NaCl), LiCl (10 mM Tris-HCl; 250 mM LiCL; 1% NP-40; 1% sodium deoxycholate; 1 mM EDTA), and TE buffers, and chromatin was eluted twice in Elution Buffer (100 mM NaHCO3; 1% SDS) at 65 °C. Input and IP samples were treated with RNase A (0.25 mg/mL), NaCl (0.6 M), and TE buffer, and incubated at 37 °C for 2 h. Proteinase K (0.4 mg/mL) and SDS (1%) were then added, followed by incubation at 55 °C for 2 h. Crosslinks were reversed overnight at 65 °C. The resulting enriched chromatin was purified with MicroChIP DiaPure columns (Diagenode C03040001) following manufacturer’s guidelines. Recovered DNA was used as template for qPCR with SYBR Green chemistry. The relative quantification of recovered DNA for each tested genomic region was calculated as *2^(Ctinput-CtIP)^* where *Ct_input_* and *Ct_IP_* are the qPCR threshold cycles relative to the input and the IP-eluted chromatin respectively. Obtained values were then normalized to the mean of the negative controls.

### Primer design for ChIP-qPCR

Primers for ChIP-qPCR were designed by identifying genomic regions of interest using the UCSC Genome Browser, based on the human genome assembly GRCh38/hg38. Regions were selected to encompass known or predicted SMAD2/3 binding sites within promoter or enhancer regions of target genes. Primers were then designed using Primer-BLAST (NCBI) and sequences are listed in Table 2.

**Table 2.**
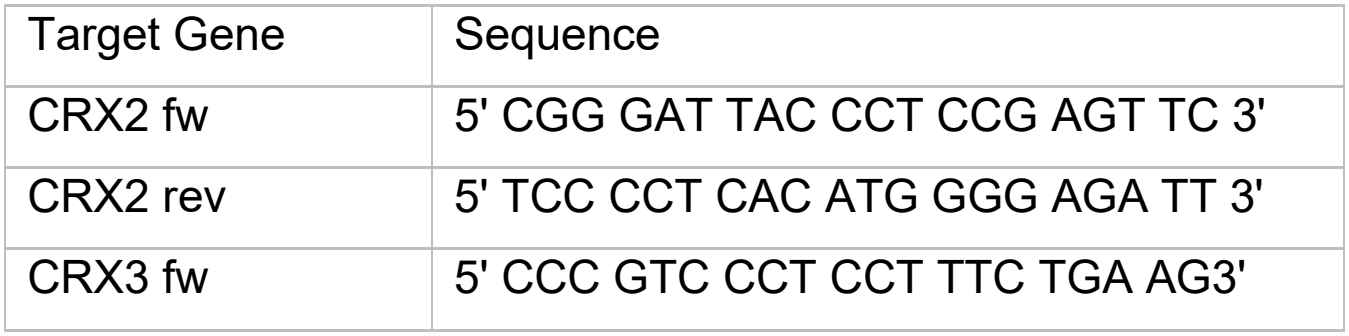
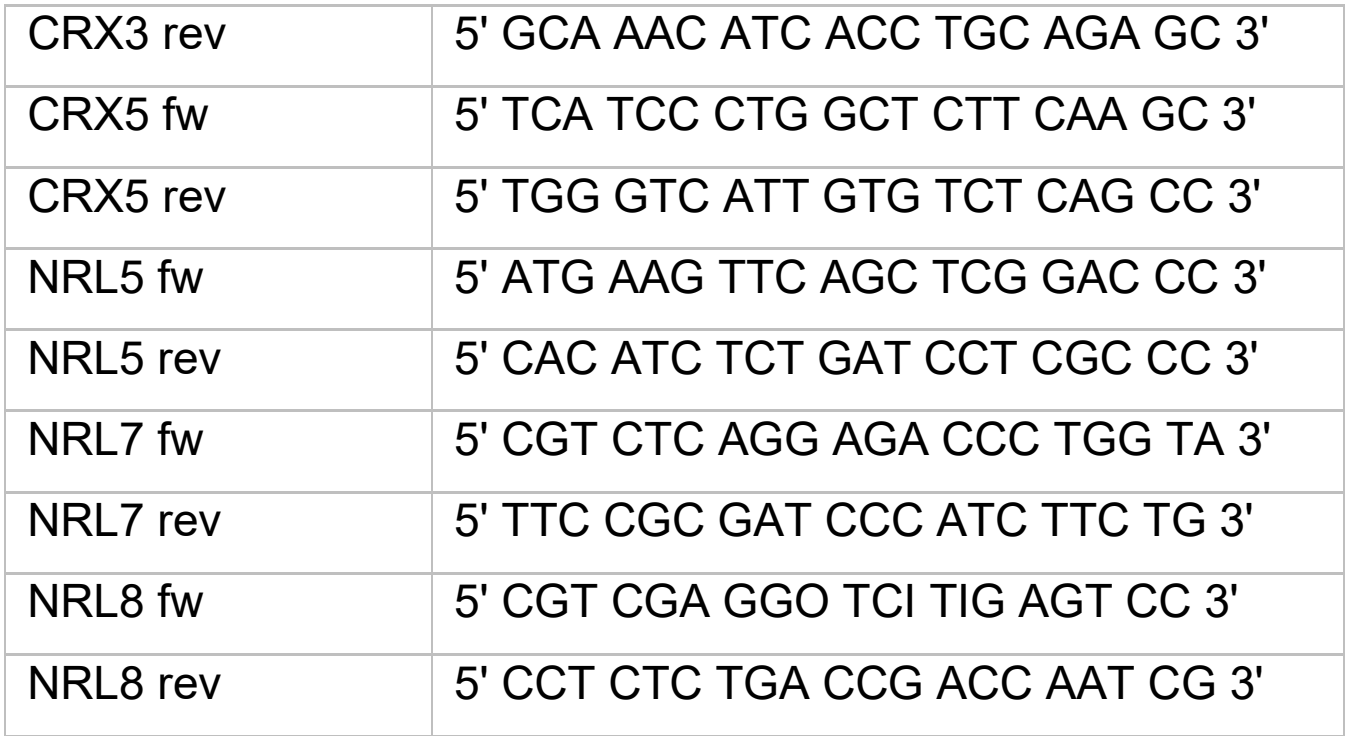
Primer sequence for ChIP-qPCR. Fw: forward; Rev: reverse.

### Quantification and statistical analysis

Quantification software is specified within each relevant Methods subsection. Data analysis and visualization were performed in GraphPad Prism v10.6.1 and R. In R we used ggplot2, ggpubr, ComplexHeatmap, EnhancedVolcano, rstatix, and survminer to generate box/violin plots, heatmaps, volcano plots, run statistical tests, and produce Kaplan–Meier curves. For two-group comparisons we used unpaired, two-tailed Student’s t tests. For experiments with more than two groups we used one-way ANOVA with appropriate multiple-comparison corrections (e.g., Dunnett, as specified in figure legends). For designs with two factors, we used two-way ANOVA with post-hoc multiple-comparison procedures as indicated. Survival was analyzed with Kaplan–Meier estimates and log-rank tests. P-values, n (biological replicates, and mice per group), the definition of error bars (e.g., mean ± SEM), and scale bars are reported on the figures and in their legends. Assumptions for parametric tests were assessed as appropriate; alternative non-parametric tests were used when required and are stated in the legends.

## Supplemental information

**Supplementary figure 1.**
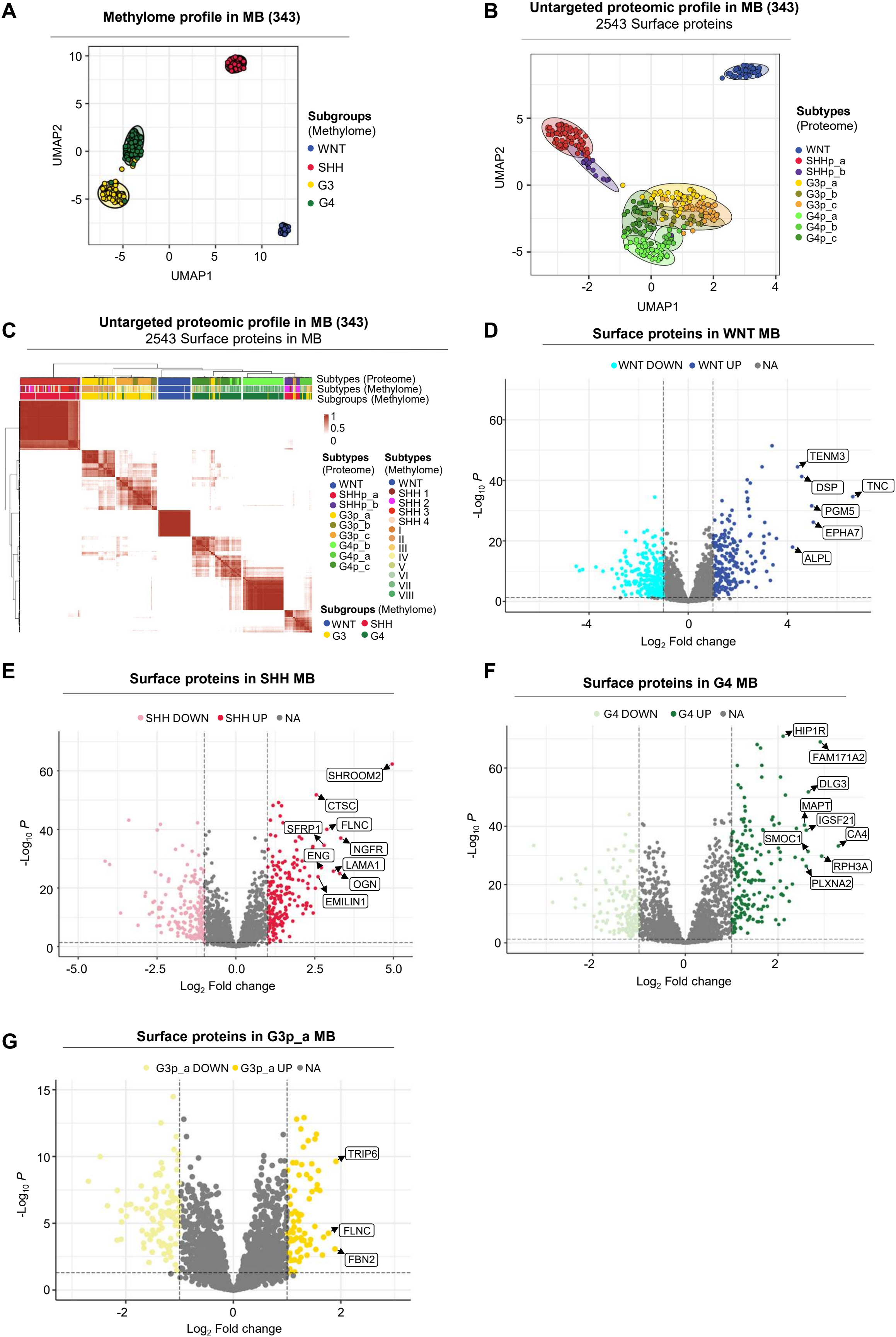
Characterization of surface-protein profiles in MB subgroups. (**A-B**) UMAP visualization based on the expression of 2,543 cell-surface proteins in the 343 fresh-frozen MB patient samples from our cohort, colored by methylome subgroup (**A**) and proteome-defined subtypes (**B**). (**C**) Unsupervised consensus clustering of 2,543 cell-surface proteins across our medulloblastoma cohort. The top annotation bars display, from the top to the bottom, proteomic subtypes, methylome subtypes, and methylome subgroups. (**D-F**) Volcano plots of differentially expressed surface proteins in WNT (**D**), SHH (**E**), and G4 (**F**) subgroups. (**G**) Volcano plots of differentially expressed surface proteins in G3p_a subtype.

**Supplementary figure 2.**
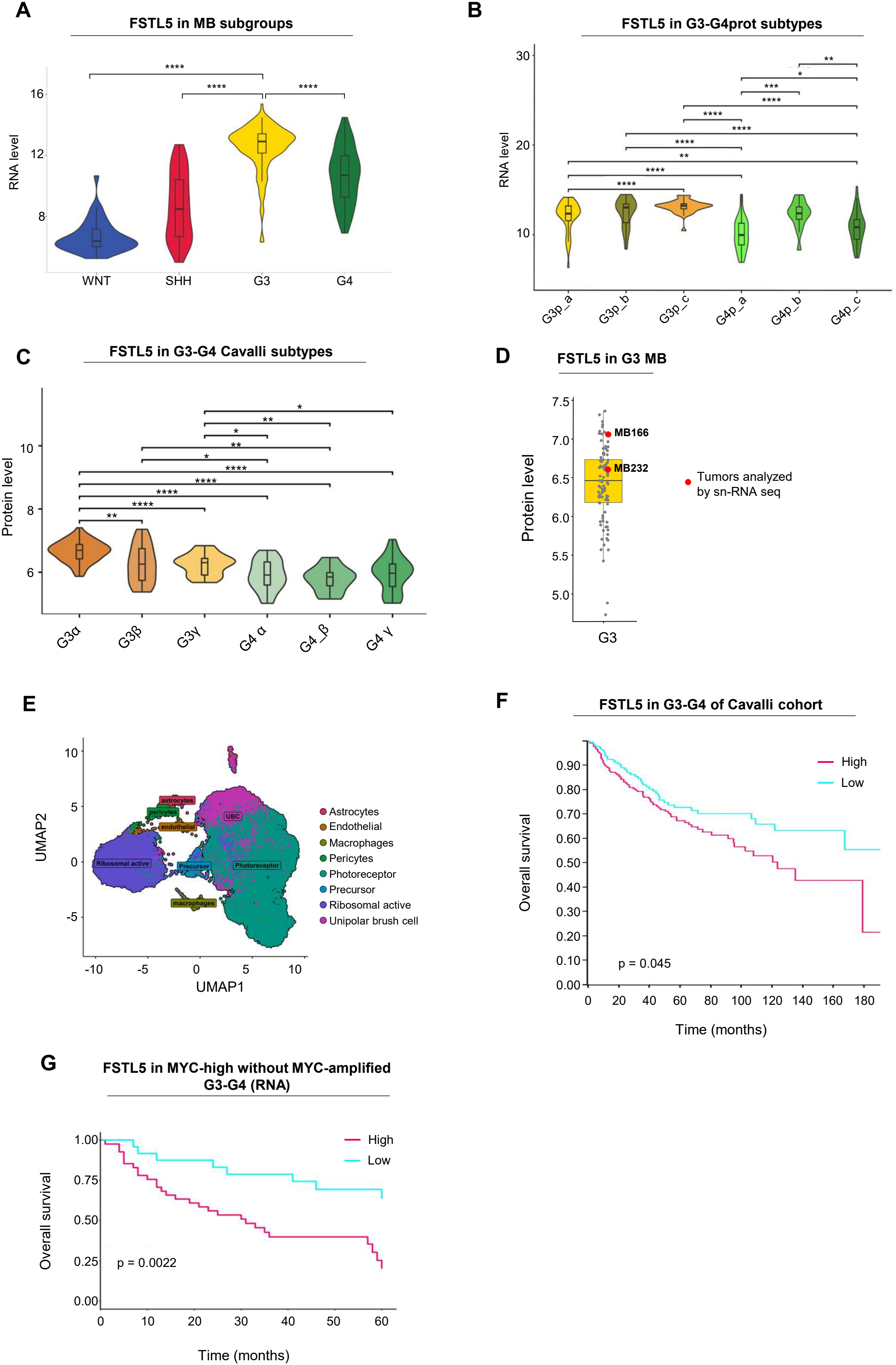
High expression of FSTL5 protein correlates with poor prognosis in MB_G3_. (**A, B**) Violin plots of *FSTL5* RNA level across MB subgroups (**A**) and across G3 and G4 proteomic subtypes (**B**). Statistical significance was calculated using unpaired Student’s *t*-test (*p <0.05; **p<0.01; ***p<0.001; ****p<0.0001). (**C**) Violin plots of FSTL5 protein expression across G3 and G4 Cavalli subtypes. Statistical significance was calculated using unpaired Student’s *t*-test *p<0.05; **p<0.01; ****p<0.0001. (**D**) Boxplot of FSTL5 protein expression in G3 MB form COMICS cohort. The two tumors analyzed by sn-RNA sequencing are highlighted in red. (**E**) UMAP visualization of cells from two G3p_c tumors. Clusters were annotated using their functional annotation or representative genes (**F**) Overall survival of G3-G4 MB patients within Cavalli *et al.*^9^ cohort separated into high (n=215) or low (n=162) groups using expression cutoff mode of R2 tool. Statistical significance was calculated by log-rank test. (**G**) Overall survival of G3-G4 MB patients with high *MYC* expression without amplification (according to mean expression), separated into high (n=41) or low (n=24) groups according to the mean expression of *FSTL5*. Statistical significance was calculated by log-rank test.

**Supplementary figure 3.**
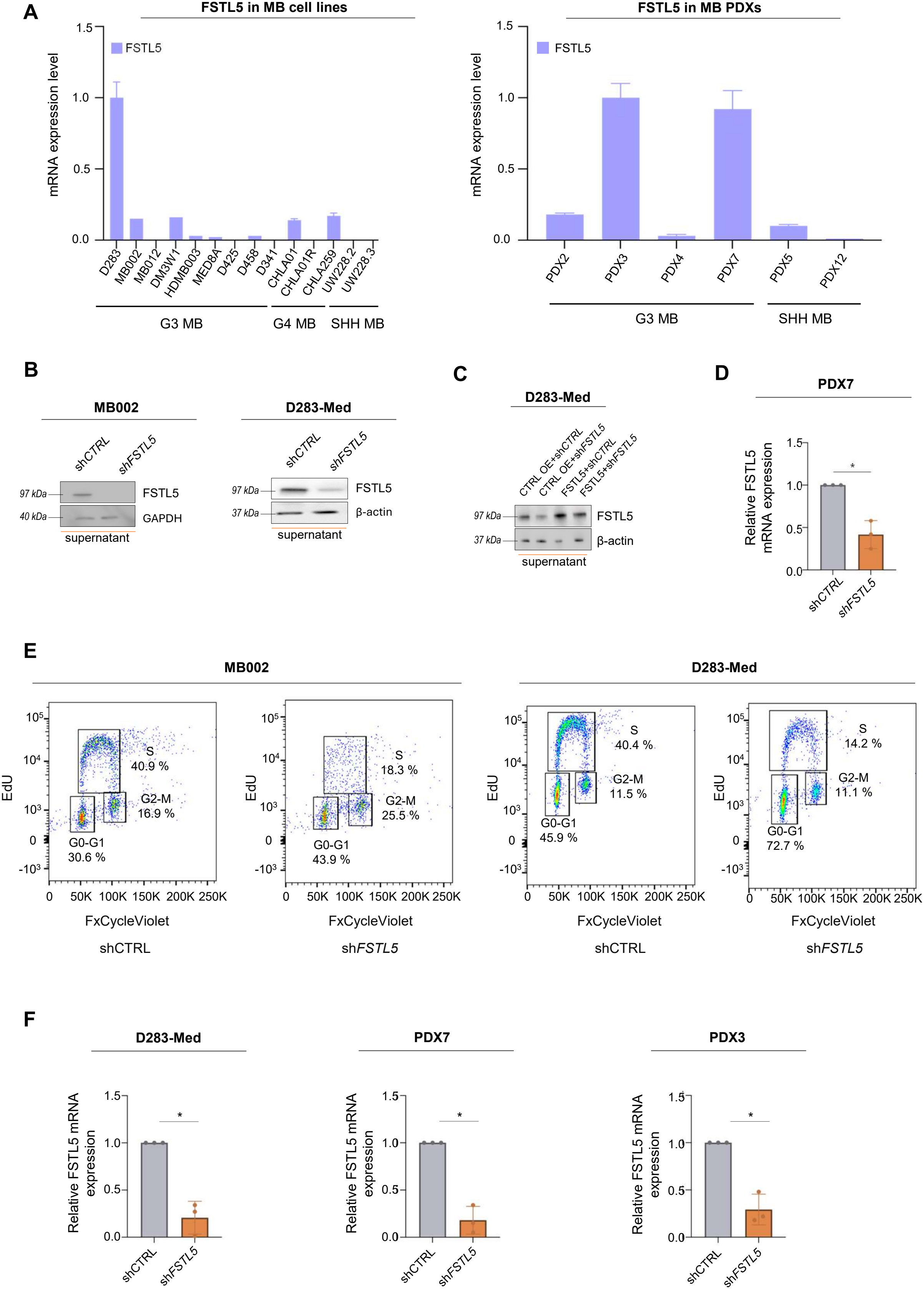
FSTL5 promotes proliferation and tumor growth in G3 medulloblastoma. (**A**) RT-qPCR of *FSTL5* across G3, G4 and SHH MB cell lines (left) and across G3 and SHH MB PDXs (right). Data were normalized to the endogenous housekeeping gene *GAPDH* and expressed as fold change relative to D283-cell lines (left) and PDX3 (right). Error bars show ±SD of three independent replicates. (**B**) Western blot analysis of FSTL5 in culture supernatants from MB002 and D283-Med collected 72h post-lentiviral infection as indicated and prior to cell viability and proliferation assays. GAPDH and β-Actin were used as a loading control. (**C**) Western blot analysis of FSTL5 in culture supernatants of cells transduced with a vector allowing *FSTL5* overexpression (*FSTL5* OE) or a control vector (CTRL OE) for 72h, then transduced with indicated shRNAs for an additional 72h. The cells used here correspond to the proliferation assay shown in Figure 3B (**D**) RT-qPCR of *FSTL5* in PDX7 cells 72h after infection with the indicated vectors. Data were normalized to the endogenous housekeeping gene *GAPDH* and expressed as the fold change (FC) relative to control sample values. Values are mean ± SD of three independent experiments. (**E**) Representative flow-cytometry dot plots of EdU incorporation *vs* DNA content (FxCycle Violet) in MB002 and D283-Med cell lines 4 days after shRNAs transduction and 1h after EdU incubation. Gates define G0-G1, S, G2-M phases. Percentages were gated and calculated in FlowJo and are shown within each gate. (**F**) RT-qPCR of *FSTL5* in tumors collected from mice previously orthotopically injected with D283-Med, PDX7 or PDX3 expressing either shCTRL or sh*FSTL5.* Data were normalized to the endogenous housekeeping gene *β-*Actin and expressed as FC relative to control sample values. Values are mean ± SD of three biological samples/replicates.

**Supplementary figure 4.**
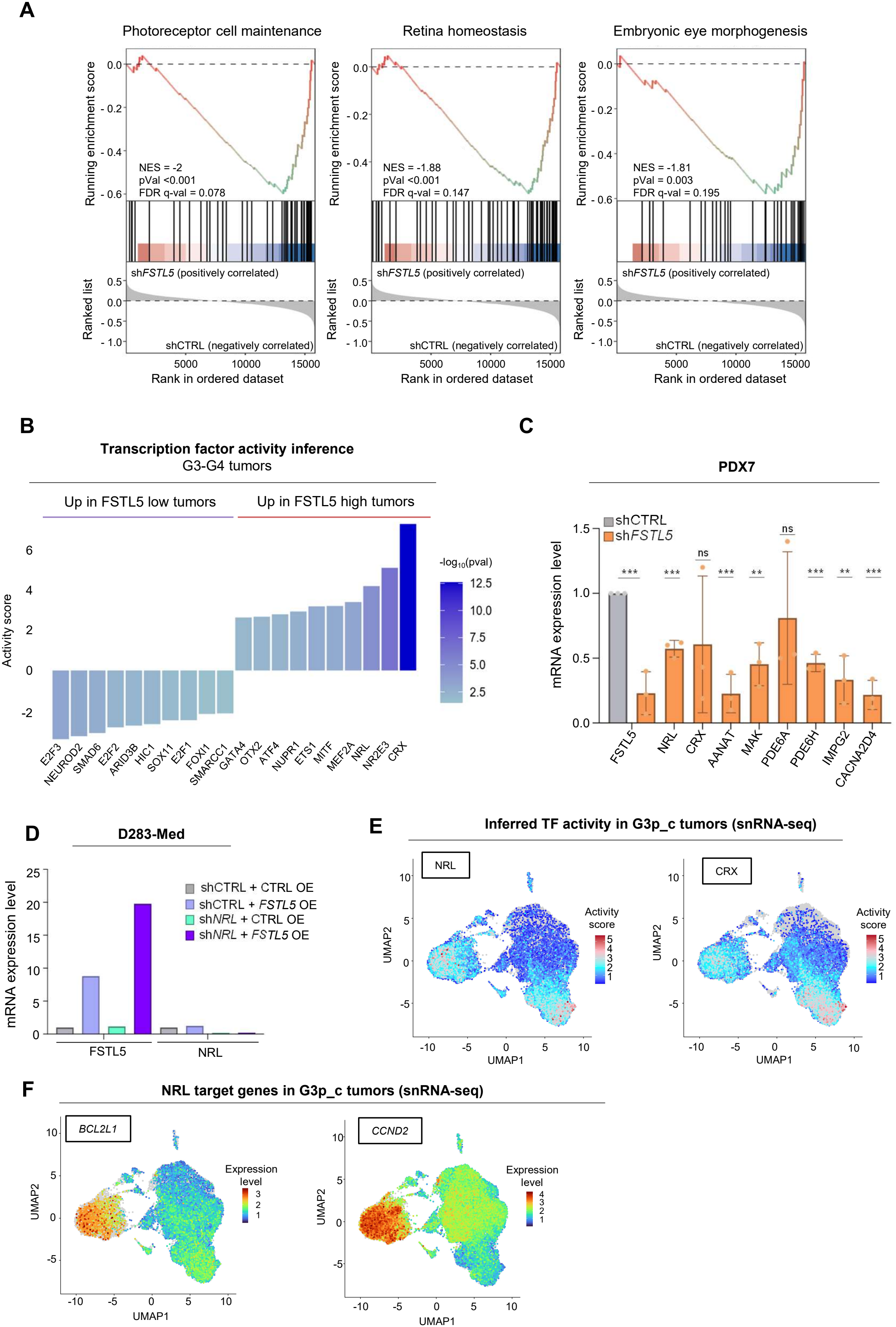
FSTL5 regulates a photoreceptor-associated transcriptional program in G3 medulloblastoma. (**A**) Gene set enrichment analysis (GSEA) plots of RNA-seq data comparing sh*FSTL5* to shCTRL cells showing enrichment of genes involved in photoreceptor maintenance (left), retina homeostasis (middle), and embryonic eye morphogenesis (right). For each gene set, genes are ranked by differential expression between sh*FSTL5* and shCTRL (ranked list, bottom), and the running enrichment score (top) shows enrichment of genes sets in shCTRL condition. (**B**) Transcription-factor activity inference (decoupleR) in MB patient cohort stratified by *FSTL5* expression levels. TF activity was estimated across G3-G4 tumors and compared between *FSTL5*-high and *FSTL5*-low group. Bars represent the difference in activity between the two groups, with positive values indicating higher inferred activity in *FSTL5-*high tumors and negative values indicating higher inferred activity in *FSTL5*-low tumors. Bars are colored according to -log(pval). (**C**) RT-qPCR for *FSTL5, NRL, CRX, AANAT, MAK, PDE6A, PDE6H, IMPG2*, and *CACNA2D4* expression in PDX7 cells following FSTL5 knockdown relative to shCTRL. Data were normalized to the endogenous housekeeping gene *GAPDH* and expressed as fold change *vs* control. Values are mean ± SD of three independent experiments. Multiple unpaired two-tailed *t*-tests were used for gene-wise comparisons: *p<0.05; **p<0.01;***p<0.001; ****p<0.0001; ns: not significant. (**D**) RT-qPCR for *FSTL5* and *NRL* expression in D283-Med cells in D283-Med first transduced with *FSTL5* overexpression (*FSTL5* OE) or a control vector (CTRL OE) for 72h, then infected with indicated shRNAs for an additional 72h. Data were normalized to the endogenous housekeeping gene *GAPDH* and expressed as fold change *vs* control. This RT-qPCR was performed on cells used for the representative proliferation assay from Figure 4F. (**E**) UMAP feature plot showing the inferred activity of NRL and CRX using decoupleR tool on single nucleus RNA-seq (snRNA-seq) of two G3p_c tumors. (**F**) UMAP feature plot showing *BCL2L1* and *CCND2* expression from single nucleus RNA-seq (snRNA-seq) of two G3p_c tumors.

**Supplementary figure 5.**
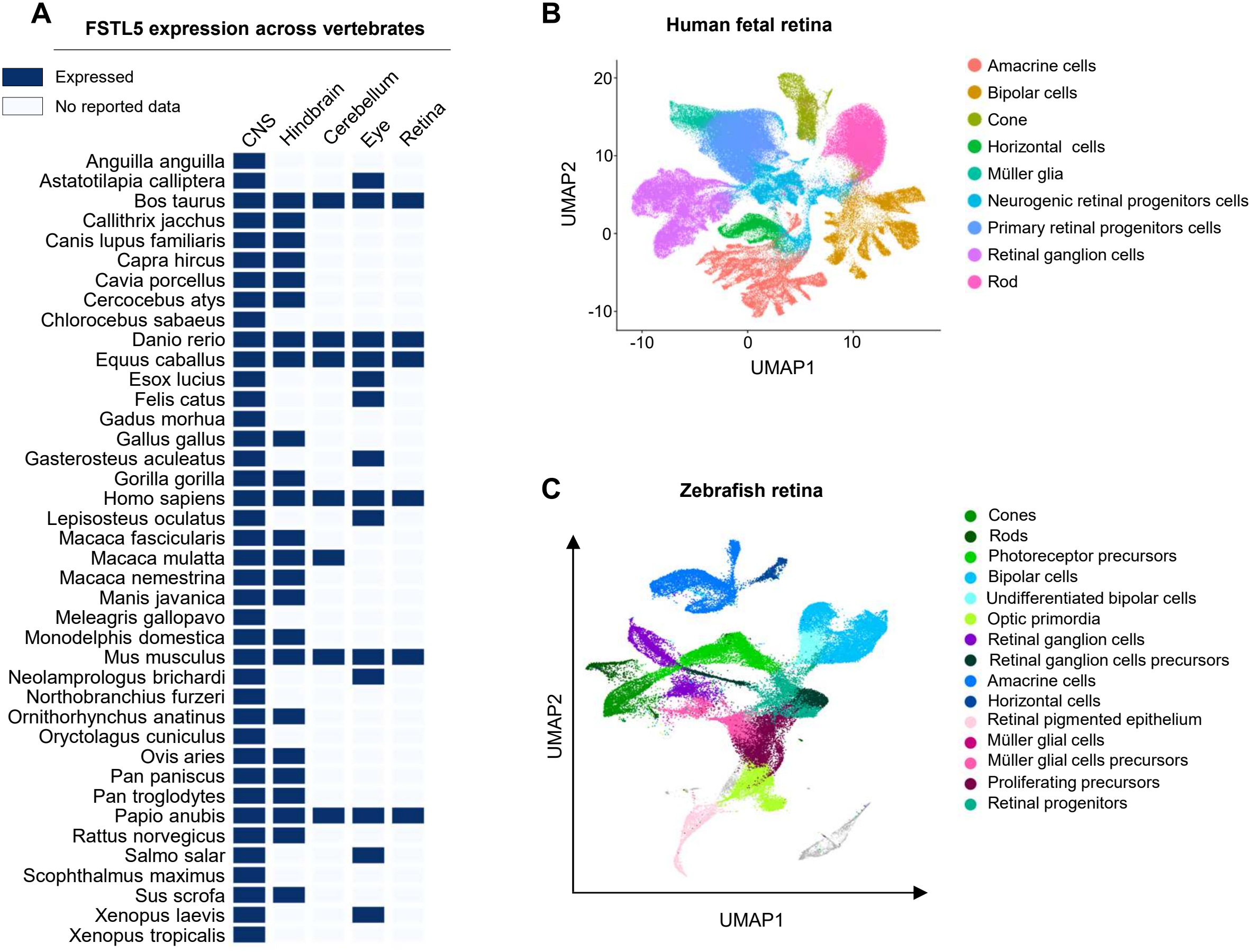
FSTL5 is expressed in the retina where it plays a physiological role. (**A**) Heatmap representing the expression of *FSTL5 a*cross vertebrate species in different organs and tissues. A dark blue rectangle indicates that *FSTL5* is expressed, and a light blue rectangle indicates that no data is available regarding the expression of *FSTL5* in this organ or tissue. Data were obtained from Bgee database. (**B**) UMAP of published scRNA seq data from human fetal retina (8-24 wpc)^35^, colored by annotated retinal major classes. (**C**) UMAP representation of published scRNA-seq data (Daniocell^37^) of the retina of zebrafish larvae from 14 to 120 hours post fertilization (hpf).

**Supplementary figure 6.**
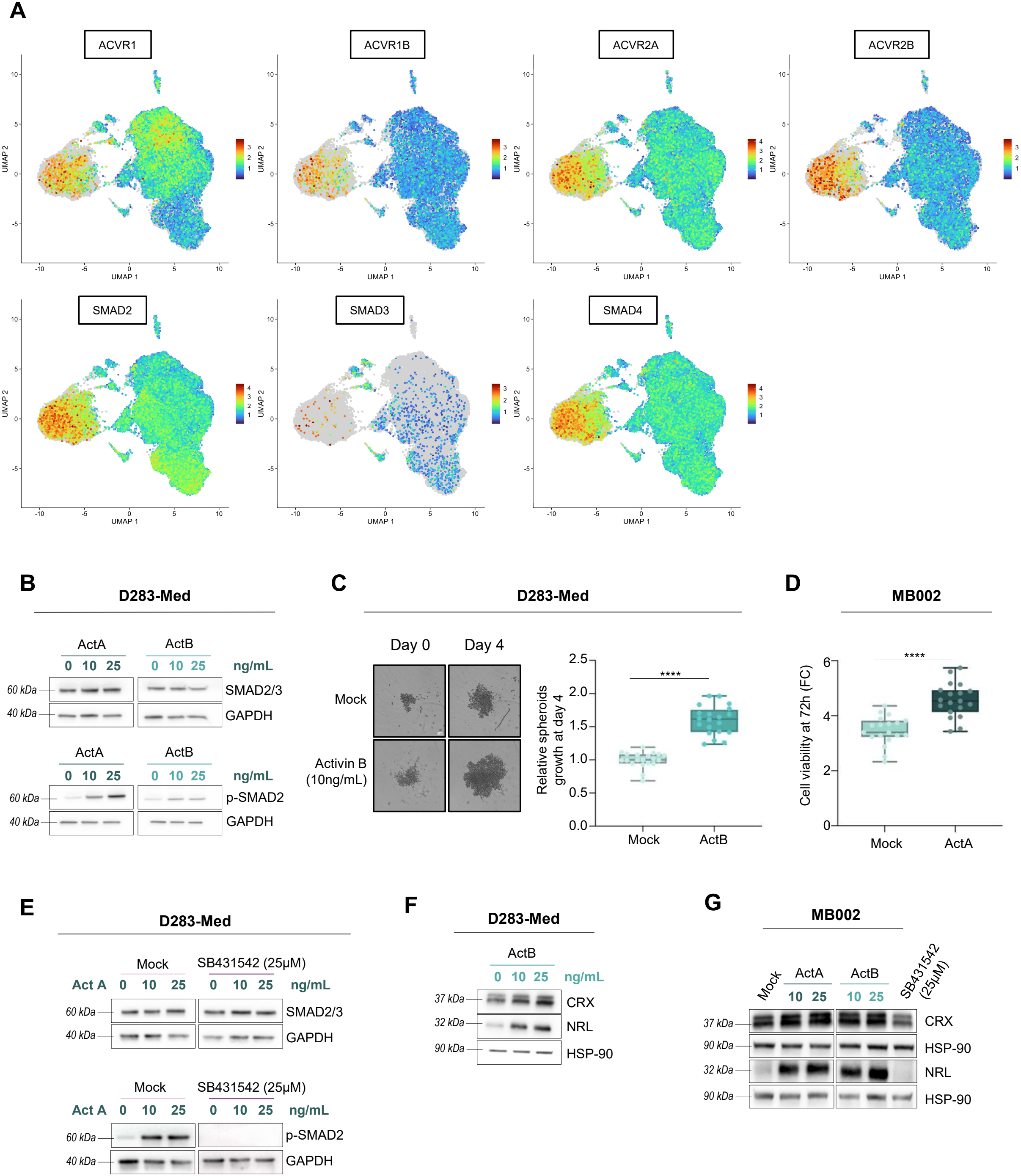
Activin signaling regulates NRL and CRX expression. (**A**) UMAP feature plot showing Type I (ACVR1 and ACVR1B) and Type II (ACVR2A and ACVR2B) Activin receptors and SMADs expression from single cell RNA-seq (scRNA-seq) of two G3p_c tumors. (**B**) Western blot analysis of total SMAD2 and phosho-SMAD2 (p-SMAD2) in D283-Med following a 1h Activin A or Activin B treatment at 10 or 25 ng/mL. GAPDH was used as loading control. (**C**) *Left panel*: Representative IncuCyte images of D283-Med spheroids at Day 0 and Day 4 of Activin B treatment at 10ng/mL (scale bar 100μm). *Right panel*: Boxplot of relative D283-Med spheroids growth at Day 4 after mock (light blue) or Activin B (ActB, light green) treatment. Each spheroid area was measured over 4 days and normalized to the area of the corresponding spheroid at Day 0. D4/D0 ratio was normalized relative to control condition to obtain relative growth. Data are pooled from three independent biological experiments, with dots representing technical replicates, and statistical significance was determined by Mann-Whitney test (****p<0.0001). (**D**) Boxplot showing cell viability measured using CellTiter-GLO 3D assay in MB002 treated with mock (light blue) or Activin A (ActA, green) at 10ng/mL for 72h. Cell viability is expressed as fold change (FC) of value at 72h relative to the mean T0 value of the corresponding biological replicate. Individual points represent technical replicates from three independent biological replicates. Statistical significance was determined by a two-tailed Mann-Whitney test (***p<0.001). (**E**) Western blot analysis of total SMAD2/3 and phosho-SMAD2 (p-SMAD2) in D283-Med pre-treated with mock or SB431542 (25μM) for 1h and then then co-treated with Activin A (10 or 25ng/mL) and SB431542 (25μM) or mock for 1h. GAPDH was used as loading control. (**F**) Representative western blot analysis of CRX and NRL in D283-Med cells treated with Activin B (10 or 25ng/mL) for 24h. HSP-90 was used as loading control. (**G**) Representative immunoblot analysis of CRX and NRL levels in MB002 cells treated with Activin A or Activin B (10 or 25ng/mL), or SB431542 (25μM).

**Supplementary Table S1.** Differential expression of cell-surface proteins in each subgroup of MB

**Supplementary Table S2.** Differential expression of cell-surface proteins in each proteomic subtype of G3 MB

